# Exploring RNA-seq data to assess the metatranscriptome of microbiomes of field crops

**DOI:** 10.64898/2026.12.26.776824

**Authors:** Leli Li, Radha Sivarajan Sajeevan, Andreas Gisel, Erik Alexandersson

**Affiliations:** Department of Biology, Lund University, Lund, Sweden; Department of Plant Protection Biology, Swedish University of Agricultural Sciences, Alnarp, Sweden; Institute of Biomedical Technologies, National Research Council of Italy (CNR), Bari, Italy; International Institute of Tropical Agriculture (IITA), Ibadan, Nigeria

**Keywords:** metatranscriptome, microbial classification, bioinformatics analysis, Kraken2, MEGAN6

## Abstract

**Background:** Existing crop RNA-seq data offer an opportunity to study plant-associated microbial communities. We compared two taxonomic classification workflows and examined how their outputs affected microbial taxon detection and analyses of community composition in potato and cassava datasets.

**Results:** We analysed leaf RNA-seq data from field-grown and controlled-climate potato and storage-root RNA-seq data from cassava. After host filtering, Kraken2 classified read pairs, whereas the DIAMOND-MEGAN6 (DM) pipeline classified assembled contigs. Community analyses used taxa detected by both workflows within each dataset. In field-grown potato, both workflows detected an association between sampling site and fungal community composition at the family, genus and species levels. In controlled-climate potato, both detected cultivar-associated differences in bacterial composition at the family and genus levels. In cassava, associations with root colour varied by workflow and microbial group. In a genotype-level sensitivity analysis, these associations remained significant for DM bacterial and Kraken2 fungal communities. Across six simulated RNA-seq samples, the dataset-level overlapping set included all 30 source species and all 29 source genera, with fewer non-source detections than either workflow alone at these taxonomic levels. At the species level, precision was 62.50% for the overlapping set, compared with 12.45% for Kraken2 and 44.78% for DM. At the family level, the overlapping set included 24 of 28 source families.

**Conclusions:** Existing crop RNA-seq data can be used to explore plant-associated microbial profiles, but inferred community patterns may depend on workflow choice. The mock benchmark supports using overlapping taxa to reduce non-source detections, without establishing greater accuracy of ecological inferences in the empirical datasets.

## Introduction

Many microorganisms live in association with plants, and together with their hosts form assemblages known as ‘holobionts’. The plant microbiota affects many aspects of plant life, including growth, development, disease resistance, and stress tolerance (Hassani et al., 2018). Agricultural systems would benefit from a deeper understanding of the structure and function of the plant microbiome, which includes phyllosphere and rhizosphere microorganisms, as beneficial microbes can increase plant nutrient uptake and resistance to disease and stress (Gupta et al., 2021). To this end, culture-dependent and culture-independent approaches are available for studying plant-microbe communities, and advances in next-generation sequencing (NGS) technology now allow researchers to gain greater insight into the composition of the microbial communities associated with the rhizo- and phyllospheres. For example, a comparison of culture-dependent and culture-independent approaches in a study of bacteria in the apple phyllosphere showed that culture-independent methods revealed higher numbers and a greater variety of bacteria on apple leaves than culture-dependent methods (Yashiro et al., 2011).

So far, NGS-based studies of microbial communities have commonly used DNA-based approaches, including targeted PCR-amplicon sequencing of internal transcribed spacer (ITS) regions and 16S rRNA genes, as well as shotgun metagenomics. However, a large body of transcriptome data obtained by RNA-seq from different crops and environments remains relatively unexplored and could provide additional insights into plant–microbe interactions.

Metatranscriptomics examines RNA from microbial communities to characterize detectable transcripts and their inferred functions at the time of sampling (Aguiar-Pulido et al., 2016; Dubey et al., 2020). It can give a snapshot of microbial gene expression, giving insight into the taxonomic structure and diversity of potentially active microorganisms in a specific sample (Dubey et al., 2020). As many soil microorganisms can be dormant, DNA-based community profiles may not fully reflect the physiologically active members of a community (Bever et al., 2012). In oilseed rape, for example, Gkarmiri et al. (2017) used RNA stable-isotope probing combined with marker-gene amplicon sequencing and found significant differences between DNA- and RNA-based microbial community profiles in roots and rhizosphere soil.

Metatranscriptomics has also been used in grapevine to characterize wood-associated microbial communities and investigate differences associated with wood health status(Nerva et al., 2022). In field-collected potato leaf samples, viruses were identified from RNA-seq data (Elwan et al., 2023). Saminathan et al. (2018) analysed fruit-associated microbial communities in watermelon cultivars with red or yellow flesh using metatranscriptomics. In overwintering pepper fruits, Jo et al. (2021) compared Kraken2/Bracken with read-based and assembly-based DIAMOND-MEGAN6 analyses and reported differences in taxonomic detection and diversity estimates. These studies provide a basis for further examining the effects of workflow choice on microbial community analyses using crop RNA-seq data.

There are typically two strategies for the metatranscriptomic processing of raw reads (Aguiar-Pulido et al., 2016). In one approach, the reads are mapped against a reference genome. There are several alignment tools used in this approach, including Bowtie2 (Langmead and Salzberg, 2012), STAR (Dobin et al., 2013), and HISAT2, among others. However, the coverage and quality of the reference sequences generally limit the effectiveness of this method. Alternatively, transcriptomic reads can be assembled into longer fragments called contigs. A widely used tool to assemble RNA-seq data is Trinity (Grabherr et al., 2011). De novo assembly does not require a reference genome or existing transcript annotations, but its performance depends on factors such as sequencing depth, transcript abundance, and sequence complexity. Given the limitations of both approaches, our study compared two microbial classification workflows: Kraken2 for short, unassembled reads and the DIAMOND-MEGAN6 (DM) pipeline for assembled contigs.

Three different RNA-seq datasets were analysed to characterize microbial communities associated with potato and cassava. The first dataset comprised RNA-seq data from leaves of three potato cultivars grown at two sites in southern and northern Sweden, representing contrasting field environments (Resjö et al., 2024). The second dataset comprised mRNA-seq data from potato leaves collected under controlled-climate conditions (Sajeevan et al., 2023). The third dataset comprised total RNA-seq data from storage-root tissue of cassava varieties with different root β-carotene contents (Olayide et al., 2023).

Potato (*Solanum tuberosum* L.) and cassava (*Manihot esculenta* Crantz) are two of the most important food crops in the world. As a major staple crop worldwide, potato is an important part of the diet in Sweden (Eriksson et al., 2016). Cassava is an important food crop primarily grown in tropical environments. It can be a significant food source during periods of food shortage due to its high tolerance to environmental stress and long harvest window (El-Sharkawy, 2004). The purpose of this study is to use existing RNA-seq data to characterize bacterial and fungal communities associated with potato leaves and cassava storage-root tissue, and to compare two microbial classification workflows in terms of taxonomic detection and downstream community analyses. We also investigated associations between microbial community composition and geographical location, potato cultivar, or cassava root-colour group within the respective datasets. In addition, simulated RNA-seq samples of known microbial composition were used to evaluate the taxon-detection performance of the overlapping taxa identified by both workflows.

## Materials and methods

### Plant material and RNA extraction

Field-grown potato RNA-seq data were obtained from the field experiment described by Resjö et al. (2024). The present analysis included 18 leaf samples from potato cultivars Désirée, Bintje, and King Edward, with three samples per cultivar at each of two field sites: Borgeby (55.75° N, 13.05° E) in southern Sweden and Umeå (63.81° N, 20.23° E) in northern Sweden. Leaflets were collected at a similar developmental stage (from the third leaf from the top) and immediately flash-frozen in liquid nitrogen.

Controlled-environment potato RNA-seq data were obtained from a broader experimental series that included the published early blight experiment (Sajeevan et al., 2023). The present analysis included nine mock-inoculated leaf samples from Bintje, Désirée, and King Edward, collected 18 h after treatment, with three biological replicates per cultivar. Plants were grown in an artificial-light chamber and mock-inoculated with sterile water containing 0.01% (v/v) Tween 20. Leaf discs were collected and immediately flash-frozen in liquid nitrogen.

For both potato datasets, total RNA was extracted from approximately 100 mg of leaf tissue using the RNeasy Plant Mini Kit (Qiagen) with DNase treatment. RNA concentration and purity were assessed using an ND-1000 NanoDrop spectrophotometer. RNA integrity was evaluated using an Experion Automated Electrophoresis System for the field samples and an Agilent 2100 Bioanalyser for the controlled-environment samples.

Cassava RNA-seq data were obtained from the same project as the published cassava transcriptome study (Olayide et al., 2023). Cassava plants differing in storage-root colour were grown in a randomised block design at the International Institute of Tropical Agriculture, Nigeria (7.49° N, 3.88° E). Storage roots were collected from 240-day-old plants, peeled, chopped into small cubes and mixed, flash-frozen in liquid nitrogen, and stored at -80 °C. The present analysis included 36 storage-root samples, comprising three samples for each of 12 sample-code groups (A, B, C, D, G, H, I, J, L, O, P, and R). The 12 sample-code groups were assigned to four root-colour groups: white, light yellow, middle yellow, and heavy yellow. Sample-level root-colour assignments are listed in Table S1. RNA was extracted using a combined CTAB and spin-column method, and its quantity and quality were assessed using a NanoDrop 8000 spectrophotometer and 1.2% agarose gel electrophoresis.

### Library preparation and RNA sequencing

Libraries from controlled-environment potato samples were prepared from poly(A)-selected RNA using the Illumina TruSeq Stranded mRNA kit. Libraries from field-grown potato and cassava samples were prepared from total RNA using the Illumina TruSeq Stranded Total RNA kit with Ribo-Zero Gold treatment. Field-grown potato and cassava libraries were sequenced as 150-bp paired-end reads on an Illumina NovaSeq S4 platform. Controlled-environment potato libraries were sequenced on an Illumina NovaSeq 6000 S4 platform with paired-end 151-bp reads, as recorded in the sequencing delivery report.

The field-grown potato and cassava sequencing data are available under project accessions PRJNA1002643 and PRJEB48562, respectively. The controlled-environment Désirée samples are available under PRJNA867676.

### Bioinformatic processing and microbial taxonomic profiling

#### Read preprocessing and host-read removal

The raw RNA-seq reads were trimmed using Trimmomatic (v0.39; Bolger et al., 2014) to remove adapter sequences and low-quality bases, with the following parameters: ILLUMINACLIP:TruSeq3-PE-2.fa:2:30:10, SLIDINGWINDOW:5:20, and MINLEN:70. The trimmed read pairs were mapped to the corresponding host reference genome to remove host-derived reads. For potato, the DM 1-3 516 R44 v6.1 assembly downloaded from SpudDB (Pham et al., 2020) was used as the reference genome. For cassava, the *Manihot esculenta* v8.1 assembly from JGI Phytozome (Goodstein et al., 2012) was used as the reference genome. Mapping was performed using STAR (v2.7.10a) (Dobin et al., 2013), and unmapped read pairs were retained using --outReadsUnmapped Fastx for further analysis. The STAR indices were generated with --genomeSAindexNbases 13.

#### Secondary filtering of residual plant-derived reads

To remove residual plant-derived reads not detected by host-genome mapping, the unmapped reads output by STAR were searched separately against a DIAMOND database built from reviewed Viridiplantae protein sequences (taxon ID 33090) downloaded in FASTA format from UniProtKB/Swiss-Prot via the UniProt API (The UniProt Consortium, 2025; retrieved in May 2025). The searches were performed using DIAMOND blastx (v2.0.15; Buchfink et al., 2015) with an E-value threshold of 1 × 10⁻⁵. Reads with at least one Viridiplantae hit were removed using SeqKit (v2.13.0; Shen et al., 2024), and seqkit pair was then used to retain complete read pairs.

#### Construction of bacterial and fungal protein reference databases

This study employed two microbial approaches: Kraken2 (Wood et al., 2019) for short, unassembled reads and the DM pipeline (MEGAN Community Edition v6.23.4; Bağcı et al., 2021; Huson et al., 2016) for assembled contigs. Both approaches used the same bacterial and fungal protein sequences extracted from the NCBI non-redundant protein (nr) database (Sayers et al., 2021).

The NCBI-nr database was downloaded in preformatted BLAST format using the update_blastdb.pl. Taxonomic identifiers under Bacteria (taxon ID 2) and Fungi (taxon ID 4751) were retrieved using get_species_taxids.sh. The corresponding protein sequences were extracted from the nr database using blastdbcmd. These utilities were provided by NCBI BLAST+ (version 2.13.0+; Camacho et al., 2009).

#### Read-level taxonomic classification with Kraken2

The non-plant read pairs were classified using Kraken2 (v2.1.2) against the custom bacterial and fungal protein database. The NCBI taxonomy files required for database construction were obtained using kraken2-build --download-taxonomy. The Kraken2 database was constructed in protein mode using the --no-masking and --fast-build options.

Kraken2 classification was performed on paired-end reads using translated search against a protein database, with a confidence score of 0.05, following the setting used by Ye et al., (2019). A report was generated for each sample, and the reports were converted to MPA format and combined into taxon-by-sample read-count matrices using KrakenTools (Lu et al., 2022). Separate matrices were generated at the family, genus, and species levels for bacteria and fungi.

#### Read assembly and contig-level taxonomic classification

The non-plant read pairs retained after both host-filtering steps were de novo assembled using Trinity (version 2.14.0; Grabherr et al., 2011). The resulting contigs were aligned against a DIAMOND database constructed from the same bacterial and fungal protein sequences used for the Kraken2 database. Alignments were performed using DIAMOND with the --long-reads option, and the results were saved in DIAMOND alignment archive (DAA) format.

The DAA files were subsequently annotated using daa-meganizer, a command-line tool included in MEGAN Community Edition. Long-read mode was enabled with -lg and read-count assignment mode was specified with -ram readCount.

To generate the contig-count matrices, the meganized DAA files were converted to MPA format in several steps. First, taxonomic class-to-count (c2c) tables were exported using the MEGAN daa2info tool with -c2c Taxonomy -n -r, yielding three-column tables containing taxonomic rank, taxon name, and assigned count. The c2c tables were then converted to MPA format using a locally modified version of Convert_MEGAN-NCBI-c2c_to_kreport-mpa.py from PacBio’s pb-metagenomics-tools (Portik et al., 2022). The converter reconstructed NCBI taxonomic lineages and calculated cumulative counts for each taxon, including counts assigned to its descendants. Finally, as for the Kraken2 reports, the MPA files were combined into taxon-by-sample contig-count matrices using the combine_mpa.py script from KrakenTools, and separate bacterial and fungal count matrices were extracted at the family, genus, and species levels.

#### Comparative analysis of microbial communities

For each dataset, taxa represented in both the Kraken2 and the DM pipeline count matrices were retained, and the pipeline-specific counts were analysed separately. An overlapping taxon was defined as one detected in at least one sample by each workflow within a dataset, not necessarily in the same sample. The overlapping taxa were identified by exact name matching independently at the family, genus, and species levels for bacteria and fungi, with taxon names standardized by removing surrounding double quotation marks and replacing underscores with spaces.

The resulting count matrices were used for Shannon diversity analysis, principal component analysis (PCA), and PERMANOVA. For Shannon diversity, bacterial and fungal overlapping taxa were combined within each taxonomic rank and pipeline. Shannon indices were calculated using vegan::diversity (v2.7-1; Oksanen et al., 2025), with the natural logarithm and no additional transformation of the input counts. The indices were summarized descriptively by cultivar for controlled-climate potato, site-by-cultivar group for field-grown potato, and root-colour group for cassava.

For PCA, bacterial and fungal matrices were analysed separately at each taxonomic rank. The count matrices were Hellinger-transformed (Rao, 1995), and PCA was performed using vegan::rda, without scaling taxa to unit variance. PERMANOVA was conducted using vegan::adonis2, with Euclidean distances calculated from the Hellinger-transformed matrices and 9,999 permutations.

The PERMANOVA models included cultivar for controlled-climate potato; field site, cultivar, and their interaction for field-grown potato; and root-colour group for cassava. For field-grown potato, model terms were tested sequentially in the order site, cultivar, and site × cultivar, using by = “terms“. For controlled-climate potato and cassava, overall tests were performed for cultivar and root-colour group, respectively. P values were reported without multiple-testing adjustment. These analyses were performed using the vegan R package.

For the cassava dataset, a genotype-level sensitivity analysis was performed by averaging sample-level relative abundances across the three replicates for each genotype. The resulting genotype-level compositions were Hellinger-transformed and analysed by PERMANOVA with root colour as the explanatory factor, to assess whether the sample-level associations were retained at the genotype level.

For visualization, the ten overlapping species with the highest summed counts across samples within each pipeline were displayed as arrows in the species-level PCA plots.

In a separate descriptive analysis, top-ranked taxa were summarized separately for each dataset, pipeline, microbial group, and taxonomic rank, without restricting the matrices to overlapping taxa. Counts were summed across samples within each sample group, and up to ten taxa with the highest non-zero totals were selected. Sample groups were defined by cultivar for controlled-climate potato, site × cultivar for field-grown potato, and root colour for cassava.

For visualization, each taxon’s summed count was divided by the total count across all taxa in the corresponding input matrix for that sample group and multiplied by 100. The remaining taxa were combined as “Others”. These percentages were based on pooled counts, not on an average of sample-level relative abundances.

For the exploratory analysis of all potato samples, PERMANOVA used dataset group (Borgeby, Umeå or controlled-climate) as the sole explanatory factor.

#### Simulation-based evaluation of the intersection approach

To evaluate the effect of intersecting Kraken2 and DM outputs on taxon detection at the family, genus, and species levels, simulated paired-end RNA-seq datasets were generated using the R package Polyester (version 1.29.1; Frazee et al., 2015). Reads were simulated from bacterial and fungal coding sequences (CDSs) and potato transcripts, with specified read-pair counts for each template in each sample. Bacterial and fungal CDSs were derived from annotated NCBI genome assemblies (Sayers et al., 2021), with bacterial sequences originating from 24 GenBank assemblies representing 22 species and fungal sequences from eight RefSeq assemblies. The assembly accessions, including version numbers, are provided in the accompanying workflow documentation. Potato transcripts were obtained from the reference transcript sequences associated with genome assembly GCF_000226075.1 (SolTub_3.0; Xu et al., 2011). Microbial CDSs shorter than 150 nt were excluded. Bacterial and fungal CDSs and potato transcripts were imported from FASTA files using Biostrings (version 2.74.1; Pagès et al., 2024).

All 22 bacterial and eight fungal source species had positive simulated read-pair counts in each sample and were therefore included in the microbial truth set. The fungal panel comprised four species each from Ascomycota and Basidiomycota, selected using constrained random sampling such that no genera or families were repeated (seed = 20261017). Family- and genus-level truth sets were obtained from the NCBI taxonomic lineages of the source species, yielding 28 families, 29 genera, and 30 species in total. Potato was excluded from the microbial truth sets. The host templates comprised 100 randomly selected Solanum tuberosum transcripts of at least 150 nt from this reference transcript set, selected using SeqKit (seed = 56).

Six simulated samples were generated by combining two microbial expression profiles with nominal host-read-pair proportions of 0%, 0.5%, and 5%. Within each sample, non-host read pairs were allocated equally among the 30 microbial species, with a difference of at most one read pair between species. Microbial transcript weights were sampled from the integers 10– 100 for each profile and normalized within each species, while a single set of host-transcript weights, sampled from 1–10, was shared across samples. The two profiles therefore differed in within-species transcript expression rather than species-level proportions. Integer read-pair counts were assigned using the largest-remainder method, resulting in exactly 500,000 read pairs per sample. The read-length parameter was set to 150 bp, with a mean fragment length of 300 bp (SD = 50), a uniform sequencing error rate of 0.005, and a random seed of 20261326.

Simulated reads were generated in FASTA format and processed using the host-read filtering steps described above, without Trimmomatic trimming. Following STAR host mapping and secondary Viridiplantae filtering, only complete read pairs were retained. The remaining reads were classified using Kraken2 and assembled using Trinity. For the simulated datasets, Trinity was run with --seqType fa and --no_normalize_reads, disabling in silico read normalization. The assembled contigs were classified using the DM pipeline. Both classification workflows used the microbial reference databases described above.

Classification performance was evaluated at the family, genus, and species levels for bacteria and fungi separately and in combination. A taxon was considered detected when its count was greater than zero in a sample. To match the overlap definition used in the real-data downstream analyses, the main benchmark was performed at the dataset level. At each taxonomic rank, taxa detected across all six samples were pooled into a single set for each workflow, and the intersection of these two sets was defined as the dataset-level overlapping set. As an auxiliary analysis, each sample was evaluated separately, including the intersection of taxa detected by both workflows within that sample.

For set construction, taxon labels were standardized by removing surrounding quotation marks and replacing underscores with spaces. No synonym harmonization was applied before constructing the intersections. For scoring against the truth sets, NCBI scientific names and documented synonyms or equivalent names associated with the known source TaxIDs were accepted. Alternative names matching the same known TaxID were counted once. Historical differences between the classifier databases and the reference taxonomy were not otherwise harmonized.

At each taxonomic rank, true positives (TP) were detected taxa matched to the corresponding truth set, false positives (FP) were detected taxon labels that could not be matched to that truth set, and false negatives (FN) were expected taxa that were not detected. The truth sets were defined from the simulated inputs before host filtering; therefore, source taxa lost during filtering remained in the recall denominator. Recall, precision, and F1 score were calculated as follows:

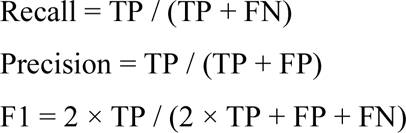

The performance metrics were calculated separately for Kraken2, the DM pipeline, and their dataset-level intersection in the main analysis, and for Kraken2, the DM pipeline, and their within-sample intersection in an additional analysis. These metrics assessed taxon detection at the family, genus, and species levels.

## Results

### Metatranscriptomic analysis workflows

Two taxonomic classification workflows, Kraken2 and the DM pipeline, were employed to characterize microbial sequences in potato leaf and cassava storage-root RNA-seq datasets. Kraken2 performed microbial classification directly on short reads, while the DM pipeline performed microbial classification on assembled contigs. The workflows are outlined in Figure 1.

**Figure 1.**
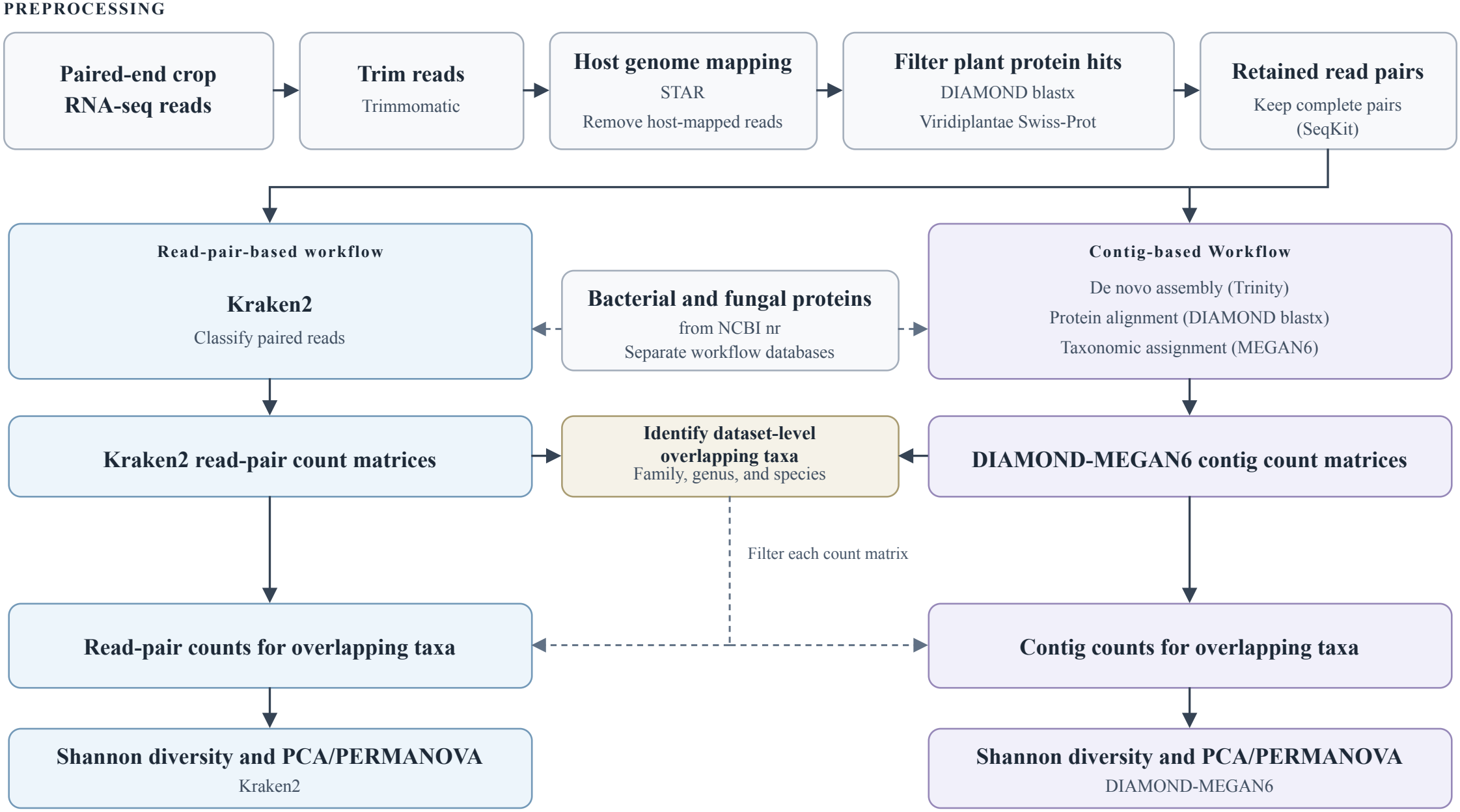
Taxonomic profiling of crop RNA-seq. Overview of the metatranscriptomic taxonomic classification workflows. Following read preprocessing and plant-read removal, Kraken2 classified read pairs directly, whereas the DM pipeline classified Trinity-assembled contigs. Dataset-level overlapping taxa were used for downstream Shannon diversity, PCA, and PERMANOVA analyses.

We examined sequence retention and taxonomic classification output for each workflow and dataset. Across all samples within each dataset, secondary alignment against Swiss-Prot Viridiplantae proteins identified at least one Viridiplantae hit in 69.81% of STAR-unmapped reads in field-grown potato, 34.14% in controlled-climate potato, and 43.21% in cassava (Table S2). Following quality trimming and two-stage plant-read removal, 2.24–13.77% of trimmed read pairs were retained as non-plant sequences across the datasets and field sites (Table 1). The proportion of non-plant reads was higher in cassava storage-root samples (13.77%) than in field-grown potato leaf samples (2.24–2.41%) and controlled-climate potato leaf samples (4.20%). Kraken2 classified 2.19–7.59% of the remaining non-plant read pairs as bacterial or fungal (Table 1).

**Table 1.** Summary of read processing and Kraken2 classification output by dataset and field site.

| **Dataset** | **Site** | **Raw read pairs** | **Trimmed read pairs** | **First mapping to host genome** | **Secondary filtering and pairing** |  |
|  |  |  |  | **Unmapped read pairs** | **Final non-plant read pairs** | **Non-plant read pairs (% of trimmed read pairs)** |
|---|---|---|---|---|---|---|
| Field-grown potato | Borgeby | 269,594,301 | 179,896,126 | 19,336,722 | 4,335,676 | 2.41% |
|  | Umeå | 297,483,757 | 201,274,832 | 19,500,143 | 4,499,040 | 2.24% |
| Controlled-climate potato |  | 199,493,349 | 153,828,678 | 11,993,140 | 6,468,017 | 4.20% |
| Cassava |  | 1,246,640,411 | 828,837,549 | 223,942,979 | 114,139,739 | 13.77% |
| **Dataset** | **Site** | **Bacterial read pairs** |  | **Fungal read pairs** |  | **Bacterial and fungal read pairs (% of non-plant read pairs)** |
|  |  | **absolute number** | **Bacterial read pairs (% of non-plant read pairs)** | **absolute number** | **Fungal read pairs (% of non-plant read pairs)** |  |
| Field-grown potato | Borgeby | 94,294 | 2.17% | 21,002 | 0.48% | 2.66% |
|  | Umeå | 90,116 | 2.00% | 8,273 | 0.18% | 2.19% |
| Controlled-climate potato |  | 359,399 | 5.56% | 131,756 | 2.04% | 7.59% |
| Cassava |  | 5,926,849 | 5.19% | 958,850 | 0.84% | 6.03% |

All counts represent read pairs summed across samples within each dataset or field site. Trimmed read pairs are complete pairs retained after quality trimming. STAR-unmapped read pairs were obtained after host-genome mapping, whereas final non-plant read pairs were retained after secondary plant-read filtering and paired-read synchronization. Non-plant read-pair percentages were calculated relative to trimmed read pairs; bacterial and fungal read-pair percentages were calculated relative to final non-plant read pairs. Percentages were calculated from unrounded counts.

For DM, 5.30–9.50% of the assembled contigs were assigned to bacteria or fungi, with the highest proportion observed in cassava (9.50%) (Table 2). More bacterial than fungal sequences were assigned in both workflows for every dataset and field site. Detailed sample-level processing and classification counts are provided in Table S1.

**Table 2.** Summary of assembly and DIAMOND-MEGAN6 classification output by dataset and field site.

| **Dataset** | **Site** | **Assembled contigs** | **Bacterial contigs** |  | **Fungal contigs** |  | **Bacterial and fungal contigs (% of assembled contigs)** |
|  |  |  | **absolute number** | **Bacterial contigs (% of assembled contigs)** | **absolute number** | **Fungal contigs (% of assembled contigs)** |  |
|---|---|---|---|---|---|---|---|
| Field-grown potato | Borgeby | 175,604 | 7,242 | 4.12% | 3,308 | 1.88% | 6.01% |
|  | Umeå | 180,388 | 7,467 | 4.14% | 2,092 | 1.16% | 5.30% |
| Controlled-climate potato |  | 328,540 | 14,136 | 4.30% | 7,321 | 2.23% | 6.53% |
| Cassava |  | 974,821 | 66,517 | 6.82% | 26,048 | 2.67% | 9.50% |

Assembled contig counts were summed across samples within each dataset or field site. Bacterial and fungal contig counts represent sequences assigned to these taxonomic groups by MEGAN6. Percentages were calculated relative to the total number of assembled contigs using unrounded counts.

At the taxonomic level, the DM pipeline detected more bacterial and fungal taxa than Kraken2 at the family, genus, and species levels in all three datasets. At the species level, the overlapping taxa between the two workflows comprised 124 bacterial and 88 fungal taxa in field-grown potato, 62 bacterial and 19 fungal taxa in controlled-climate potato, and 581 bacterial and 265 fungal taxa in cassava (Table S3).

For each sample group, the ten highest-count bacterial and fungal taxa are shown separately for each workflow at the family, genus and species levels (Figs. S3–S5).

### Microbial alpha diversity across workflows and sample groups

Shannon diversity was assessed at the family, genus, and species levels in the field-grown potato, controlled-climate potato, and cassava datasets, using the combined set of bacterial and fungal taxa overlapping between Kraken2 and the DM pipeline within each dataset (Fig. 2). Across all three datasets and taxonomic levels, Shannon indices calculated from DM contig counts were numerically higher than those calculated from Kraken2 read-pair counts, although the different counting units limit direct comparisons of their absolute values. The numerical separation between the two workflows was greatest in cassava.

**Figure 2.**
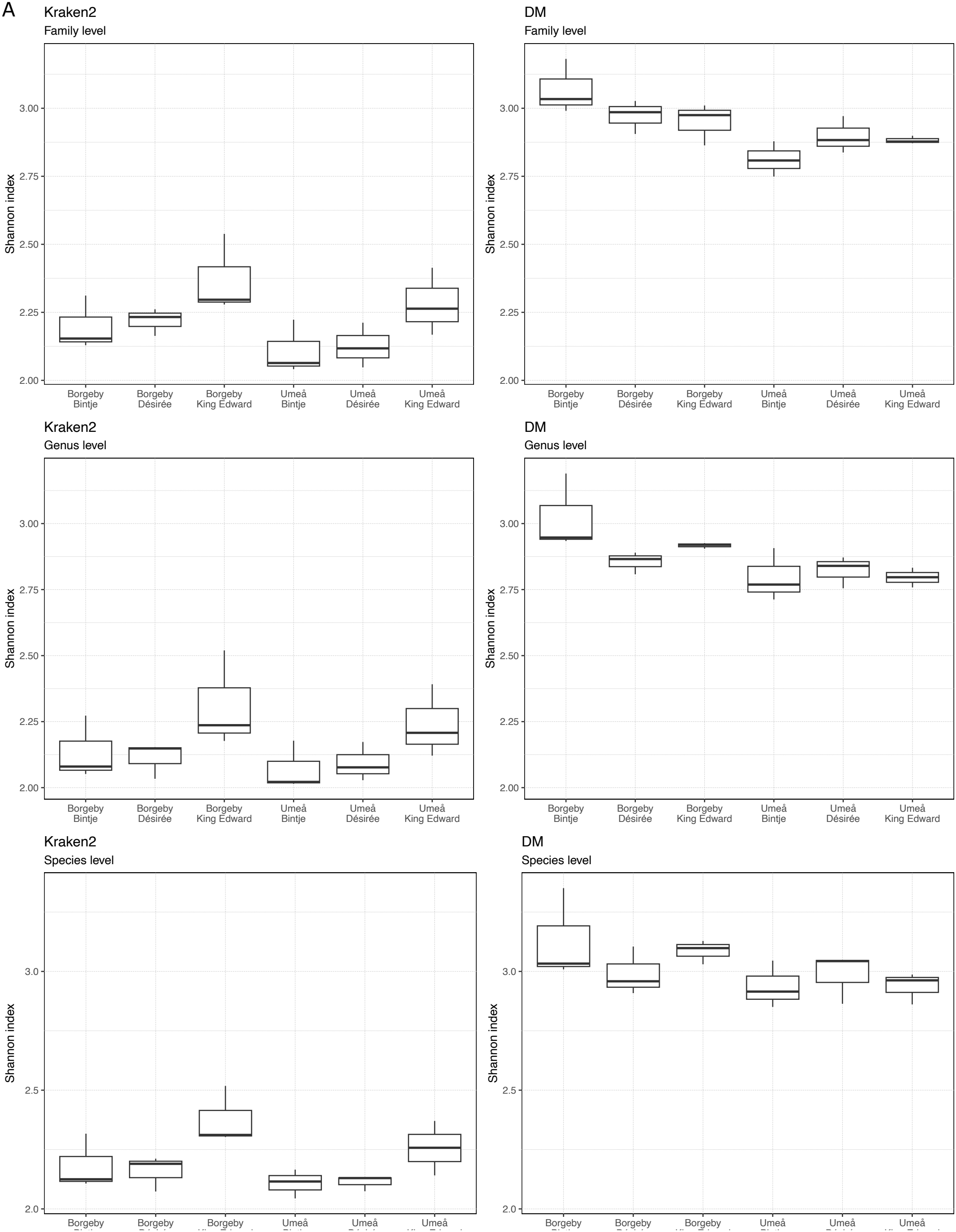
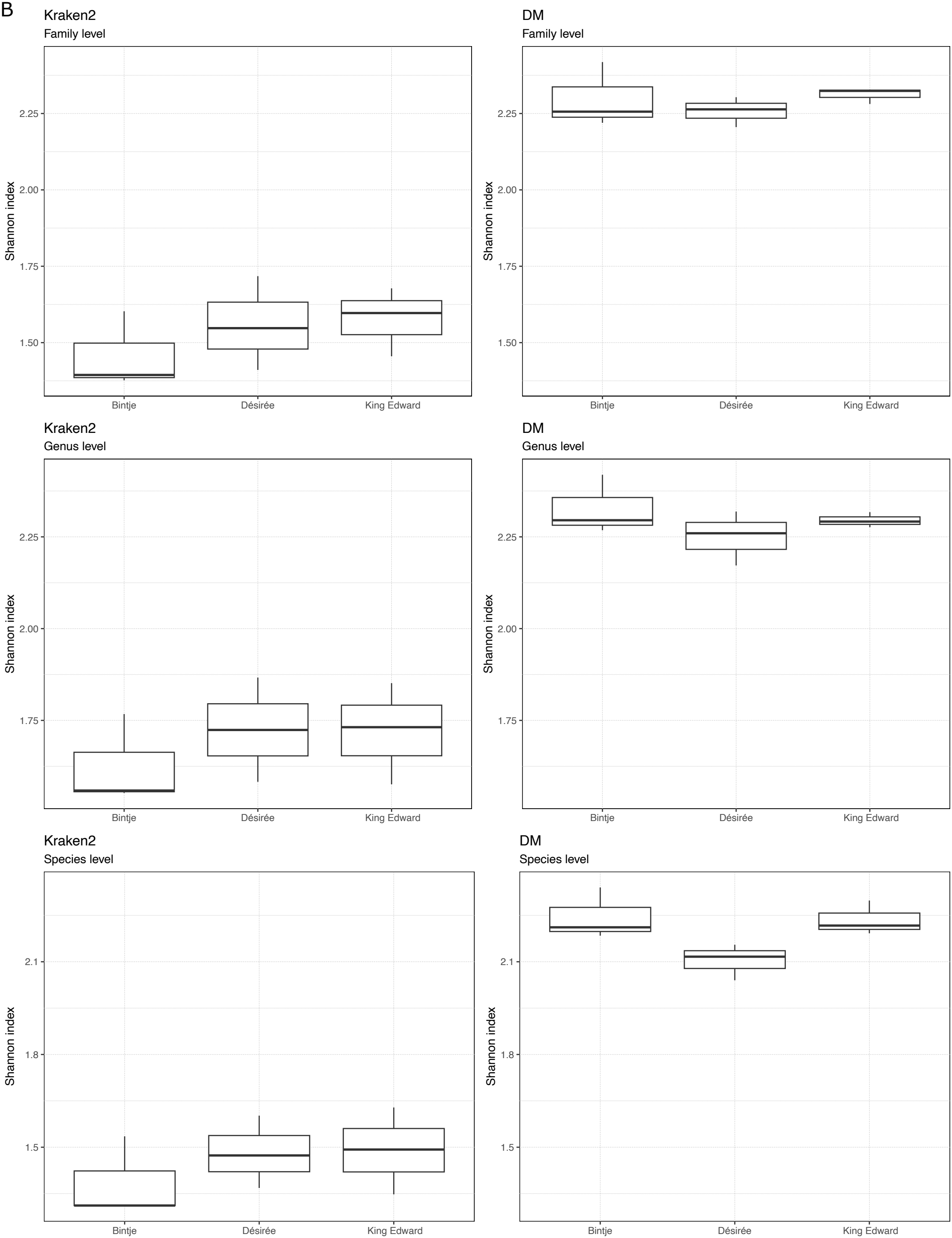
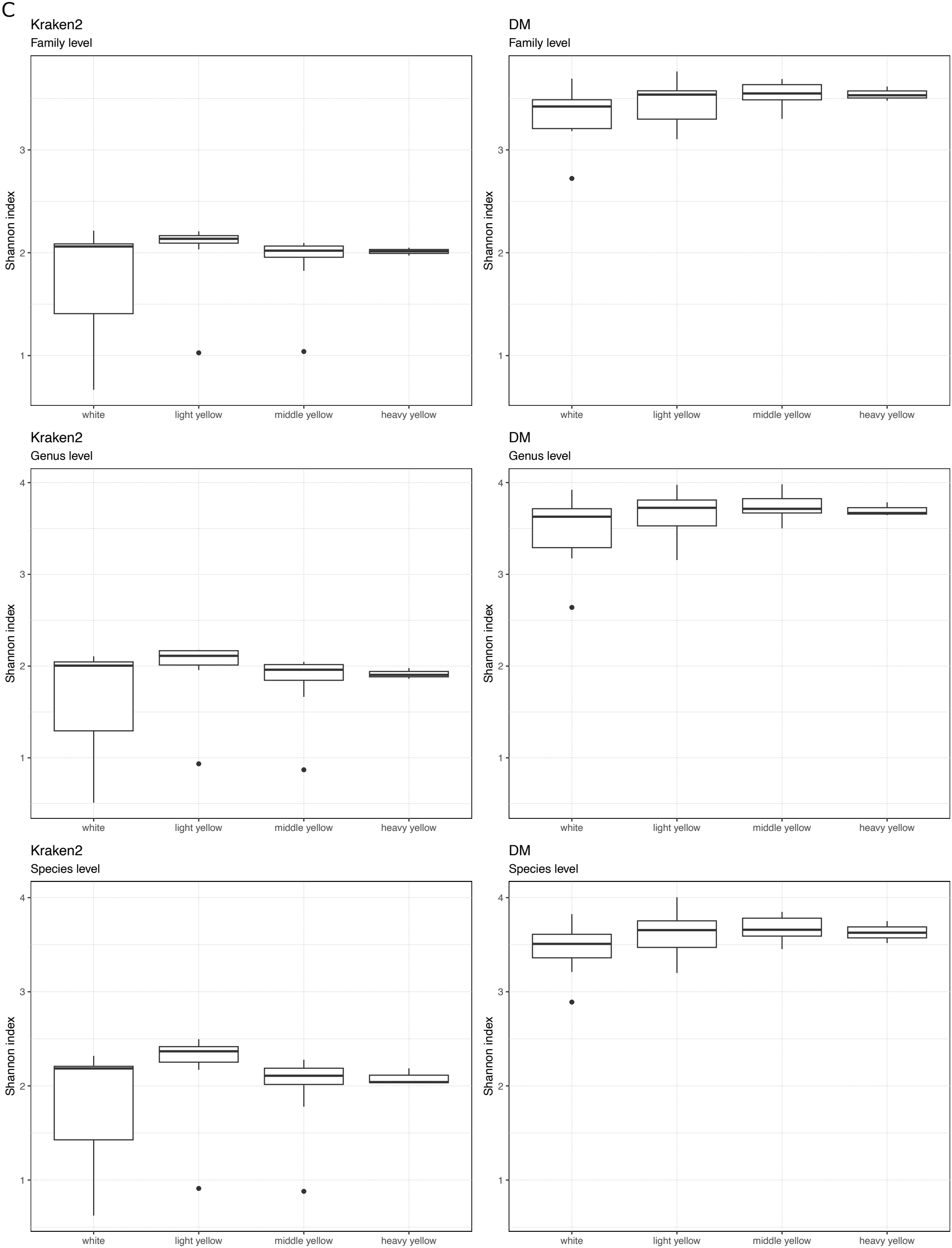
Shannon diversity across workflows and sample groups. (A) Field-grown potato. (B) Controlled-climate potato. (C) Cassava. Shannon indices were calculated at the family, genus, and species levels using the combined bacterial and fungal taxa overlapping between Kraken2 and DM within each dataset.

In field-grown potato, King Edward had the highest median Shannon index with Kraken2 at both sites across all three taxonomic levels, whereas cultivar rankings with DM varied by site and taxonomic level. Both pipelines showed higher medians in Borgeby than in Umeå for each cultivar at the family and genus levels. In controlled-climate potato, Bintje had the lowest median at all three taxonomic levels with Kraken2, whereas Désirée had the lowest median at the genus and species levels with DM. In cassava, the light-yellow group had the highest median at all three taxonomic levels with Kraken2, whereas the white-root group had the lowest median at all three taxonomic levels with DM. In cassava, the range of group medians was smaller with DM than with Kraken2 at the genus and species levels. Overall, the two workflows showed only partial agreement in the rankings of sample groups by median Shannon index.

### Mock RNA-seq benchmarking of taxonomic detection

Taxonomic detection was evaluated using six Polyester-generated mock RNA-seq samples combining two microbial expression profiles with three nominal host-read-pair proportions (0%, 0.5%, and 5%). The mock community comprised 22 bacterial and eight fungal source species, corresponding to 29 genera and 28 families. At the dataset level, Kraken2 and DM both recovered all 30 source species but detected 211 and 37 non-source species-level taxa, respectively. Restricting the analysis to taxa detected by both workflows reduced the number of non-source species-level detections to 18 while retaining all 30 source species. Accordingly, the dataset-level overlapping set showed higher species-level precision (62.50%) than either Kraken2 (12.45%) or DM (44.78%) and achieved the highest F1 score (0.769, compared with 0.221 and 0.619, respectively).

A similar pattern was observed at the genus level, where all 29 source genera were retained in the overlapping set while precision increased to 82.86%, compared with 25.89% for Kraken2 and 76.32% for DM. At the family level, the overlapping set included 24 of the 28 source families and included two non-source family labels, yielding a precision of 92.31%, recall of 85.71%, and an F1 score of 0.889. For example, Kraken2 reported Nocardiopsidaceae and DM reported its alternative spelling, Nocardiopsaceae. Although both labels matched the same source family when scored separately, this family was excluded from the name-based overlap (Table S4A). More broadly, using overlapping taxa generally reduced non-source detections compared with the individual workflows, both in the bacterial and fungal analyses and when overlap was defined within individual mock samples (Tables S4A and S4B).

### Comparison of microbial community composition between workflows in field-grown potato

In field-grown potato, PERMANOVA showed consistent associations between sampling site and fungal community composition with both workflows (Fig. 3C, D). In the corresponding PCA plots, samples from Borgeby and Umeå were generally separated along PC1 at all three taxonomic levels. With Kraken2, site explained 61.8%, 62.4%, and 37.8% of the variation at the family, genus, and species levels, respectively (P = 0.0001 at all levels). With the DM pipeline, site explained 32.4%, 33.2%, and 28.4%, respectively (P = 0.0001 at all levels).

**Figure 3.**
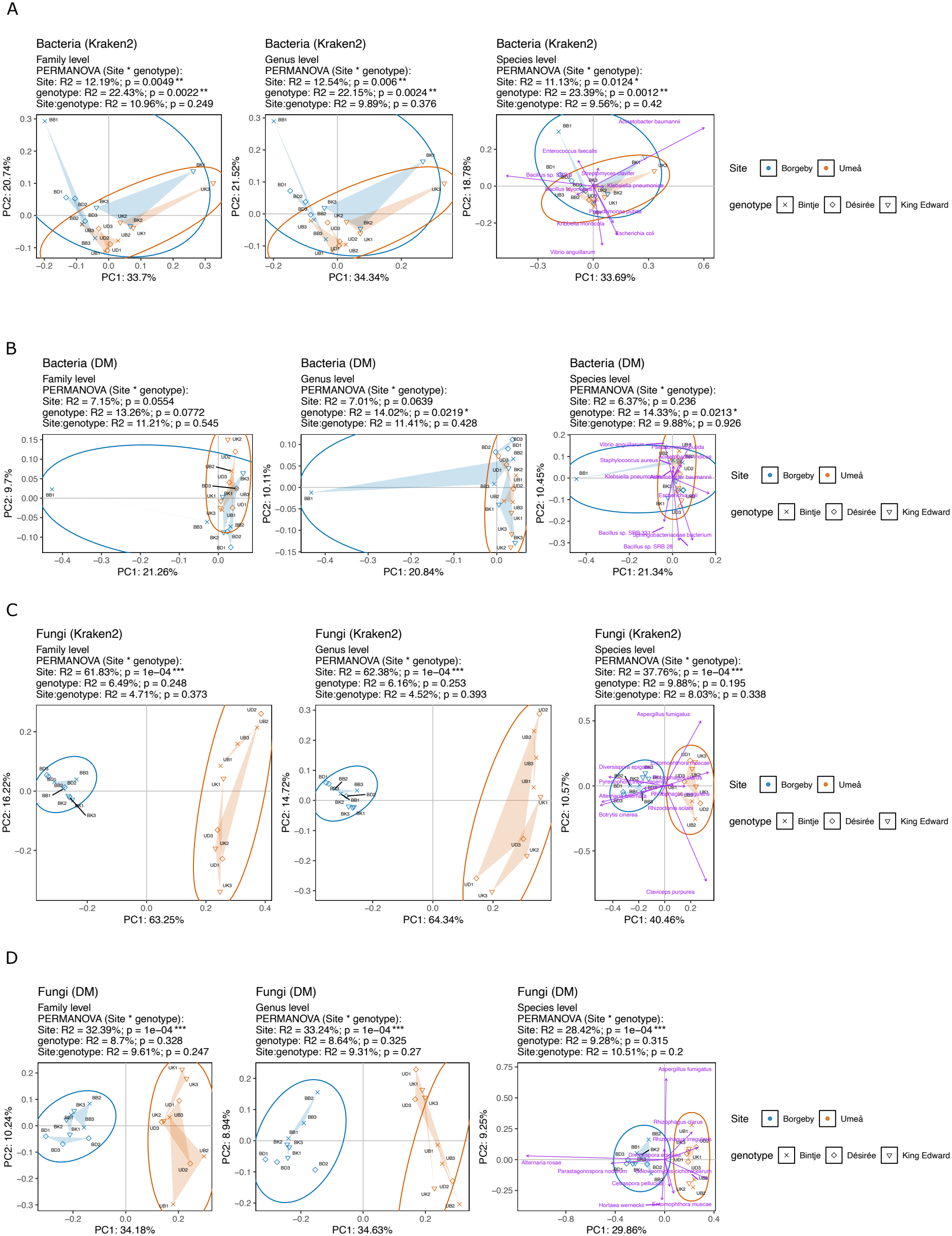
PCA of bacterial and fungal community composition in field-grown potato. (A) Kraken2 bacterial communities; (B) DM bacterial communities; (C) Kraken2 fungal communities; and (D) DM fungal communities. PCA was performed on Hellinger-transformed abundances of dataset-level overlapping taxa at the family, genus, and species levels. Colours indicate sampling site (Borgeby or Umeå), and symbols indicate genotype. Outlines enclose samples from the same site, and shaded polygons group samples by site and genotype. PERMANOVA results for site, genotype, and their interaction are shown in each panel. In the species-level plots, arrows indicate the ten overlapping species with the highest summed counts within each workflow. Asterisks indicate unadjusted P values below 0.05 (*), 0.01 (**), and 0.001 (***).

For bacterial communities analysed with Kraken2, both sampling site and genotype were associated with community composition at the family, genus, and species levels, explaining 11.1–12.5% and 22.2–23.4% of the variation, respectively (site: P = 0.0049–0.0124; genotype: P = 0.0012–0.0024), although clear clustering by either factor was not evident in the first two PCA axes (Fig. 3A). With the DM pipeline, genotype-associated differences were detected only at the genus and species levels (R² = 0.140 and 0.143; P = 0.0219 and 0.0213, respectively), whereas site was not significantly associated with bacterial community composition (Fig. 3B).

Genotype was not significantly associated with fungal community composition in either workflow, and no statistically significant site-by-genotype interaction was detected for bacterial or fungal communities at any taxonomic level.

### Comparison of microbial community composition between workflows in controlled-climate potato

For controlled-climate potato, PERMANOVA based on dataset-level overlapping taxa detected significant associations between genotype and bacterial community composition at all three taxonomic levels with Kraken2 (Fig. 4A). In the corresponding PCA plots, King Edward samples tended to separate from the other genotypes along PC1. With Kraken2, genotype explained 53.5%, 53.0%, and 55.3% of the variation at the family, genus, and species levels, respectively, with corresponding P values of 0.0069, 0.0064, and 0.0070. With the DM pipeline, genotype explained 29.0–31.3% of the bacterial community variation and was significantly associated with community composition at the family and genus levels, but not at the species level (P = 0.149) (Fig. 4B).

**Figure 4.**
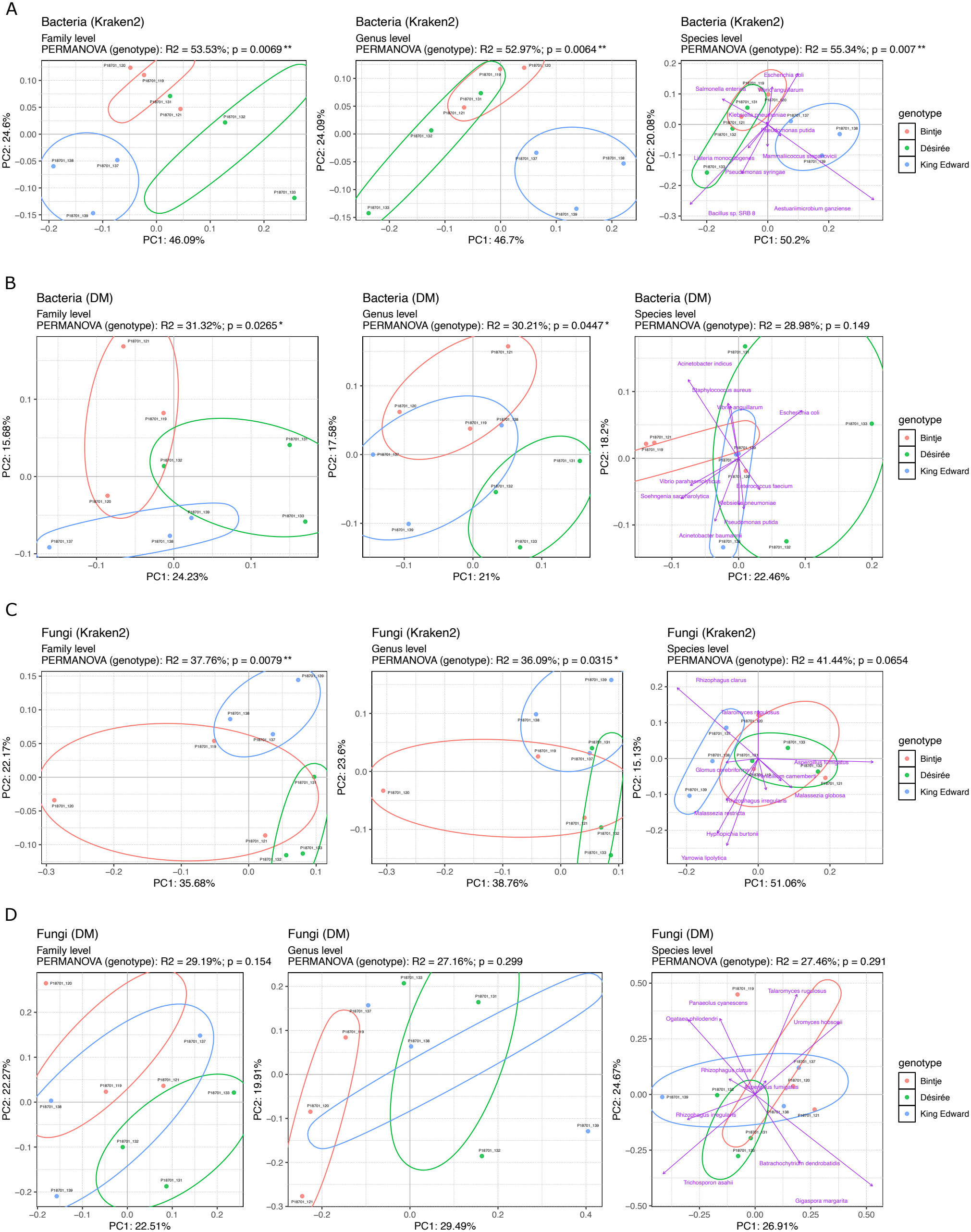
PCA of bacterial and fungal community composition in controlled-climate potato. (A) Kraken2 bacterial communities; (B) DM bacterial communities; (C) Kraken2 fungal communities; and (D) DM fungal communities. PCA was performed on Hellinger-transformed abundances of dataset-level overlapping taxa at the family, genus, and species levels. Colours indicate genotype. Outlines enclose samples of the same genotype. PERMANOVA results are shown in each panel. In the species-level plots, arrows indicate the ten overlapping species with the highest summed counts within each workflow. Asterisks indicate unadjusted P values below 0.05 (*), 0.01 (**), and 0.001 (***).

For fungal communities analysed with Kraken2, genotype-associated differences were detected at the family and genus levels (R² = 37.8% and 36.1%; P = 0.0079 and 0.0315, respectively), but not at the species level (R² = 41.4%; P = 0.0654) (Fig. 4C). No significant association between genotype and fungal community composition was detected with the DM pipeline at any taxonomic level (family: R² = 29.2%, P = 0.154; genus: R² = 27.2%, P = 0.299; species: R² = 27.5%, P = 0.291) (Fig. 4D).

An exploratory analysis of all potato samples showed differences among dataset groups (Fig. S2). Because library preparation differed between the field-grown and controlled-climate datasets, these differences could not be attributed specifically to growing conditions.

### Comparison of microbial community composition between workflows in cassava

For cassava, PCA based on dataset-level overlapping taxa showed considerable overlap among root-colour groups in most panels (Fig. 5A–D). PERMANOVA detected associations between root colour and community composition that differed between workflows and microbial groups. For bacterial communities analysed with Kraken2, root colour was significantly associated with community composition only at the species level (R² = 20.0%, P = 0.0288), but not at the family or genus levels (R² = 13.2% and 13.3%; P = 0.149 and 0.150, respectively) (Fig. 5A). With the DM pipeline, root-colour-associated differences in bacterial community composition were detected at all three taxonomic levels, with R² values of 13.9%, 13.6%, and 14.0% and corresponding P values of 0.0031, 0.0013, and 0.0012 at the family, genus, and species levels, respectively (Fig. 5B).

**Figure 5.**
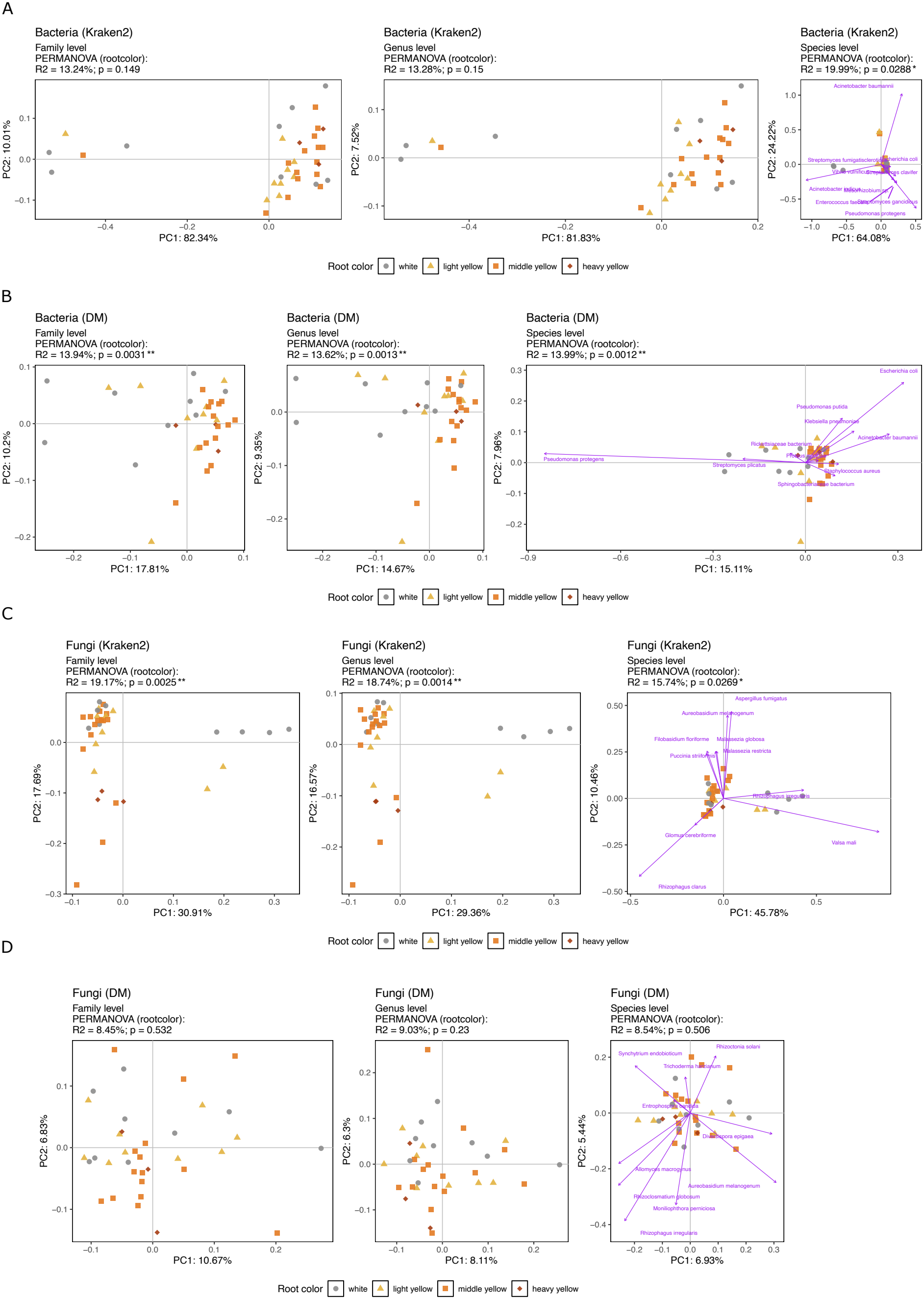
PCA of bacterial and fungal community composition in cassava. (A) Kraken2 bacterial communities; (B) DM bacterial communities; (C) Kraken2 fungal communities; and (D) DM fungal communities. PCA was performed on Hellinger-transformed abundances of dataset-level overlapping taxa at the family, genus, and species levels. Colours and symbols indicate root-colour group. PERMANOVA results are shown in each panel. In the species-level plots, arrows indicate the ten overlapping species with the highest summed counts within each workflow. Asterisks indicate unadjusted P values below 0.05 (*), 0.01 (**), and 0.001 (***).

For fungal communities analysed with Kraken2, root colour was significantly associated with community composition at all three taxonomic levels, explaining 19.2%, 18.7%, and 15.7% of the variation at the family, genus, and species levels, respectively (P = 0.0025, 0.0014, and 0.0269) (Fig. 5C). No significant root-colour association was detected for fungal community composition with DM at any taxonomic level (family: R² = 8.5%, P = 0.532; genus: R² = 9.0%, P = 0.230; species: R² = 8.5%, P = 0.506) (Fig. 5D).

In a genotype-level sensitivity analysis based on 12 equally weighted genotype profiles, root-colour associations remained significant across all three taxonomic levels for DM bacterial and Kraken2 fungal communities (Fig. S1B,C), whereas no significant association was detected for Kraken2 bacterial communities at any level, including the species-level association observed in the sample-level analysis (Fig. S1A); DM fungal communities remained non-significant (Fig. S1D).

## Discussion

### Comparison of taxonomic classification workflows

Microbial classifiers employ different strategies, including k-mer-based classification and sequence alignment against nucleotide or protein (Terrón-Camero et al., 2022). In our study, Kraken2 performed k-mer-based classification directly on read pairs, while the DM pipeline classified assembled contigs using protein sequence alignment. Although Kraken2 typically runs on nucleotide databases, we used its protein search mode with a database derived from NCBI-nr to reduce differences in reference sequence sources between the two workflows.

We found differences in taxonomic detection and downstream analyses of microbial diversity and community composition between these two workflows. The DM pipeline detected more bacterial and fungal taxa at the family, genus, and species levels (Table S3). These differences are consistent with previous studies showing that taxonomic profiling and downstream analyses are influenced by the choice of classification workflows and reference databases (Karagiannis et al., 2026; R. Xu et al., 2023). Despite restricting downstream analyses to overlapping taxa, differences in Shannon indices and PCA/PERMANOVA results remained between the two workflows. Differences in sequence processing, taxonomic classification, and counting units may contribute to these discrepancies in downstream analyses. Thus, restricting analyses to overlapping taxa did not eliminate workflow-dependent differences in community analyses, which should be considered when interpreting biological patterns.

To compare the two workflows while limiting the influence of workflow-specific detections, we used the overlapping taxa identified by both Kraken2 and the DM pipeline within each dataset for downstream analysis. Previous studies have shown that combining taxonomic classifier outputs can reduce false-positive detections, although the effects depend on how the outputs are combined and may involve a loss of recall (Garrido-Sanz et al., 2022; McIntyre et al., 2017). However, these studies did not evaluate our combination of read-pair-based and contig-based workflows or our dataset-level definition of overlapping taxa. We therefore generated six mock RNA-seq samples containing 22 bacterial and eight fungal source species and processed them using the same workflows as the empirical datasets.

Applying the same dataset-level overlap criterion as in the empirical datasets, which retained taxa detected by each workflow in at least one of the six simulated samples, we found that, for bacteria and fungi combined, the overlapping taxon set achieved higher precision and F1 scores than either workflow alone at all three taxonomic levels (Table S4A). All 30 source species and 29 source genera were retained, whereas family-level recall was lower than for either workflow alone. Some apparent family-level mismatches may partly reflect differences between NCBI taxonomy versions. For bacteria and fungi combined, the within-sample intersection yielded higher precision and F1 scores than either workflow alone in all 18 comparisons across the six simulated samples and three taxonomic levels (Table S4B). These results support the use of overlapping taxa as a conservative strategy for taxon selection under the simulated conditions. However, the overlapping set did not eliminate all false-positive detections, and taxa genuinely present in empirical samples could be excluded if detected by only one workflow. Furthermore, the benchmark evaluated taxon detection rather than the accuracy of abundance estimates or downstream community analyses. Therefore, the improved detection precision observed in the mock dataset does not establish greater accuracy of downstream ecological inferences in the empirical datasets.

### Workflow-dependent patterns in microbial community composition

Although the two workflows differed in taxonomic detection and downstream results, some associations with microbial community composition were observed with both workflows.

In field-grown potato, the association between sampling site and leaf-associated fungal community composition was evident in both workflows at all three taxonomic levels (Fig. 3C, D). This consistency suggests that the site-associated fungal pattern was less dependent on workflow choice, whereas bacterial associations with site and genotype differed between workflows (Fig. 3A, B). A previous study of potato leaf bacterial communities also reported associations with cultivar and sampling site (Saha et al., 2026). The site comparison captures the conditions at each location collectively, leaving the contribution of individual environmental factors unresolved.

In controlled-climate potato, both workflows detected cultivar-associated differences in bacterial composition at the family and genus levels (Fig. 4A, B). The bacterial association at the species level was detected only with Kraken2. Fungal associations with cultivar were also detected only with Kraken2, at the family and genus levels (Fig. 4C, D).

In cassava, associations with root colour were also detected when genotype was used as the unit of analysis for DM bacterial and Kraken2 fungal communities (Fig. S1B, C). However, the species-level association for Kraken2 bacterial communities was not detected in this analysis (Fig. S1A). Differences in endophytic bacterial and fungal community composition among cassava cultivars have also been reported (Li et al., 2020). Because each genotype belonged to a single root-colour group, the analysis could not distinguish root-colour associations from other genotype-related differences in microbial community composition.

### Potential biological relevance of selected microbial taxa

Here, we discuss selected taxa highlighted in the species-level PCA plots. We consider previous reports of their associations with plants to explore their potential relevance to potato and cassava.

In the DM pipeline results, the taxon labelled *Staphylococcus aureus* was among the ten overlapping bacterial taxa with the highest summed contig counts in both the field-grown and controlled-climate potato datasets. This species is a common human pathogen; however, its presence in the rhizosphere has been reported (Berg et al., 2005), and it has previously been isolated from the phyllosphere of *Ficus sycomorus* (Oluyemi, 2013). A 2023 study reported that *S. aureus* was among the dominant human pathogens in the vegetable phyllosphere (Lin et al., 2023). However, these sequence assignments alone do not confirm the presence of viable *S. aureus* in the sampled potato leaves.

The field-grown potato PCA plots also highlighted several fungal taxa with reported plant associations: *Alternaria alternata*, *Botrytis cinerea*, and *Diversispora epigaea* among the ten highest-count taxa in the Kraken2 results, and *Alternaria rosae* in the DM results. *D. epigaea* was also among the ten highest-count taxa in the DM results.

*A. alternata* is a fungus commonly isolated from plants, where it acts both as an endophyte and a pathogen. It can cause diseases in many crops, while it can also occur in asymptomatic associations with plants (DeMers, 2022). Compared with early blight caused by *Alternaria solani*, potato brown leaf spot disease associated with *A. alternata* has received less research attention. Reports of this disease have emerged from several countries, including the United States (Fairchild et al., 2013), China (Zheng et al., 2015), and Korea (Park et al., 2024).

*B. cinerea* is an airborne plant pathogen affecting over 200 plant species, mainly dicotyledons (Williamson et al., 2007). It has also been reported to cause leaf blotch in potato (Humphreys-Jones, 1982).

*D. epigaea* is an arbuscular mycorrhizal fungus that forms mutualistic associations with plant roots (Sun et al., 2019). Its assignment in potato leaf samples is therefore noteworthy, given its typical root-associated ecology. One possible explanation is the environmental deposition of fungal spores or other material onto leaves, although this remains unverified.

*A. rosae* is a pathogenic fungus that has received relatively little research attention. It was reported from decayed blueberries in a 2015 study, where it showed lower virulence on blueberry fruit than several other *Alternaria* species tested (Zhu & Xiao, 2015). Additionally, a local strain isolated from oat grains was tentatively identified as *A. rosae* in another study (Gannibal et al., 2022). These reports provide examples of *A. rosae* associated with other plant materials, suggesting that its assignment in potato leaf samples warrants further investigation.

In the cassava storage-root dataset, *Acinetobacter indicus* had the highest summed Kraken2 read-pair count among overlapping bacterial taxa at the species level. Previous studies provide environmental and plant-related context for this taxon. In India, *A. indicus* was initially identified in soil samples collected from sites where hexachlorocyclohexane had been disposed of (Malhotra et al., 2012). In addition, one study found that bio-priming rice seeds with the arsenic-fluoride-tolerant bacterium *A. indicus* AB-ARC can enhance rice growth and resilience in polluted fields by promoting nutrient uptake and detoxifying harmful substances (Banerjee & Roychoudhury, 2023).

Taken together, these examples highlight taxa assigned in our potato and cassava datasets that have previously been reported in plant-related contexts. These reports provide a basis for further investigating their potential associations with the sampled crops. Misclassification remains possible, particularly when closely related microorganisms share similar sequences.

## Conclusion

Analysis of existing crop RNA-seq data revealed associations between sample groups and RNA-derived microbial community composition. The association between sampling site and leaf fungal composition in field-grown potato was detected with both workflows at all three taxonomic levels. In controlled-climate potato, both workflows also detected bacterial cultivar associations at the family and genus levels. Other patterns varied with workflow and taxonomic level, including associations with cassava root colour. In cassava, some associations with root colour were also significant in the genotype-level analysis, although root colour could not be distinguished from other genotype-related differences. In the simulated dataset, selecting taxa detected by both workflows reduced non-source detections while including all source species and genera, but not all source families. Together, these findings illustrate the value of reusing crop RNA-seq data to explore microbial community composition, while highlighting the importance of workflow choice and the limitations of interpreting taxonomic detections as ecological evidence.

## Supporting information

Supplementary Results and Figures S1 to S5

Table S1. Sample information and read processing statistics

Table S2. Secondary alignment against plant proteins

Table S3. Taxonomic detection and overlap between workflows

Table S4. Taxon-detection benchmarking using simulated RNA-seq data

## Abbreviations

DM pipeline: DIAMOND-MEGAN6 pipeline
NCBI-nr: NCBI non-redundant protein database
PCA: Principal component analysis

## Declarations

### Availability of data and material

Raw RNA-seq data for field-grown potato are available under BioProject PRJNA1002643. Cassava RNA-seq data are available from the European Nucleotide Archive under project PRJEB48562. The controlled-environment potato RNA-seq data are associated with BioProject PRJNA867676, with additional samples to be deposited. The assembled contigs used in this study are available on Zenodo at https://doi.org/10.5281/zenodo.24667095. Workflow documentation and analysis scripts are available at https://github.com/leli-li/meta-transcriptome_analysis.

### Author’s contributions

E.A. and L.L. conceived the idea and the basic workflow, with input from A.G. L.L. and R.S.S. drafted the manuscript with the support of E.A. All authors have read and approved the final manuscript.

## Acknowledgements

We thank Priscilla Olayide and Svante Resjö for their help in providing the RNA-seq data from cassava and potato, respectively.

