## Supplementary Results and Figures S1 to S5 for "Exploring RNA-seq data to assess the metatranscriptome of microbiomes of field crops"

### Exploratory comparison of microbial community composition across potato datasets and workflows

An exploratory PCA of all potato samples, restricted to taxa overlapping between the two workflows, showed differences in sample distributions among dataset groups (Fig. S2). Controlled-climate samples separated from field-grown samples in bacterial communities, whereas Borgeby and Umeå samples overlapped in the first two principal components (Fig. S2A,B); fungal communities showed clearer separation among all three dataset groups (Fig. S2C,D). In PERMANOVA, dataset group explained 72.2%, 70.9%, and 74.0% of the variation in Kraken2 bacterial communities and 24.4%, 24.8%, and 29.1% in DM bacterial communities at the family, genus, and species levels, respectively. For fungal communities, the corresponding values were 78.3%, 75.1%, and 58.9% with Kraken2 and 43.9%, 38.9%, and 33.3% with DM ($P = 0.0001$ for all analyses). Because library preparation differed between the controlled-climate and field datasets, these patterns were interpreted descriptively and could not be attributed specifically to growing conditions.

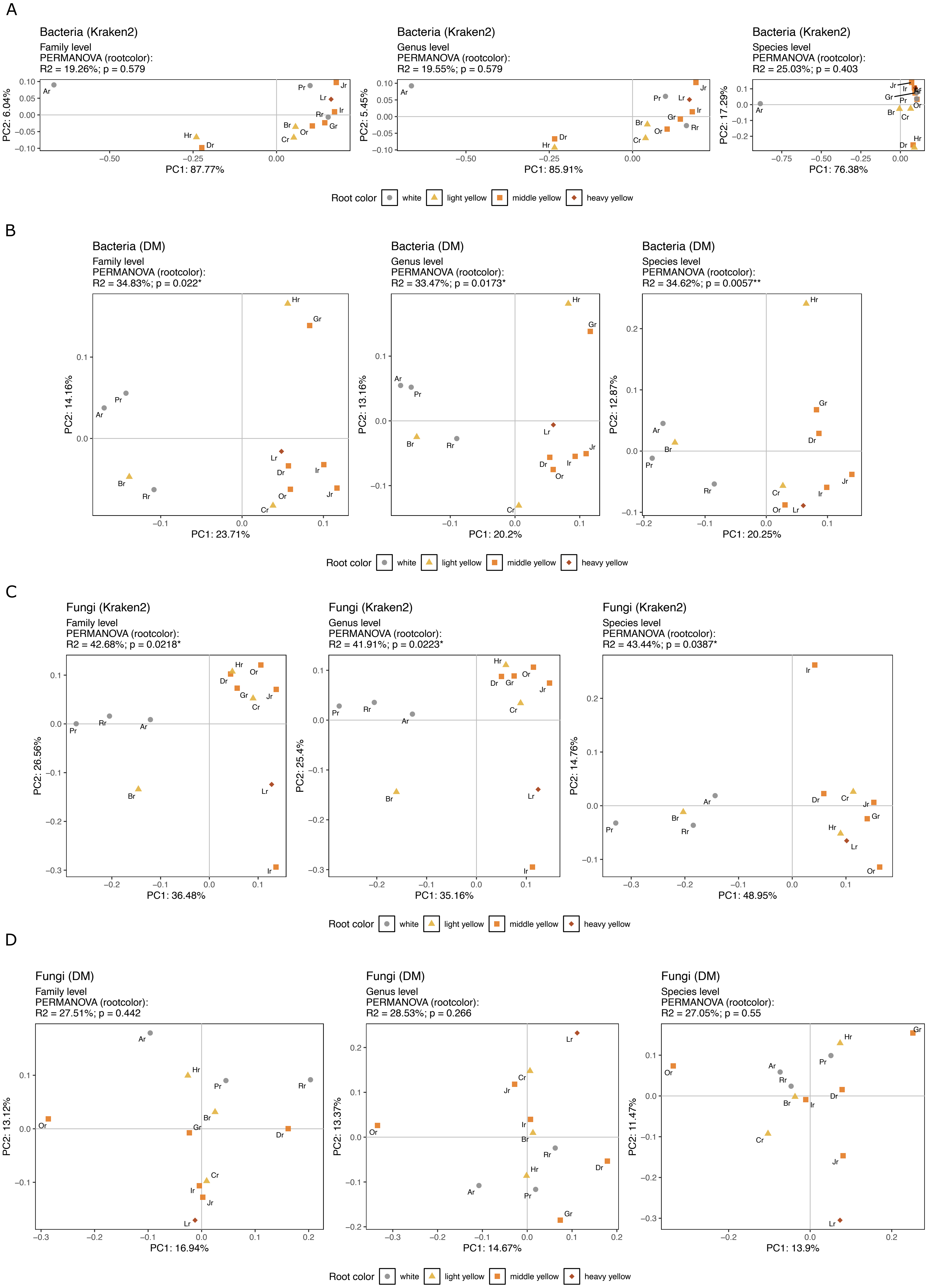


Figure S1. Genotype-level sensitivity analysis of microbial community composition in cassava. (A) Kraken2 bacterial communities; (B) DM bacterial communities; (C) Kraken2 fungal communities; and (D) DM fungal communities. PCA and PERMANOVA were performed on 12 equally weighted genotype profiles using dataset-level overlapping taxa at the family, genus, and species levels. Each point represents one genotype, and labels indicate genotype codes. Colours and symbols indicate root-colour group. Asterisks indicate unadjusted P values below 0.05 (*), 0.01 (**), and 0.001 (***).

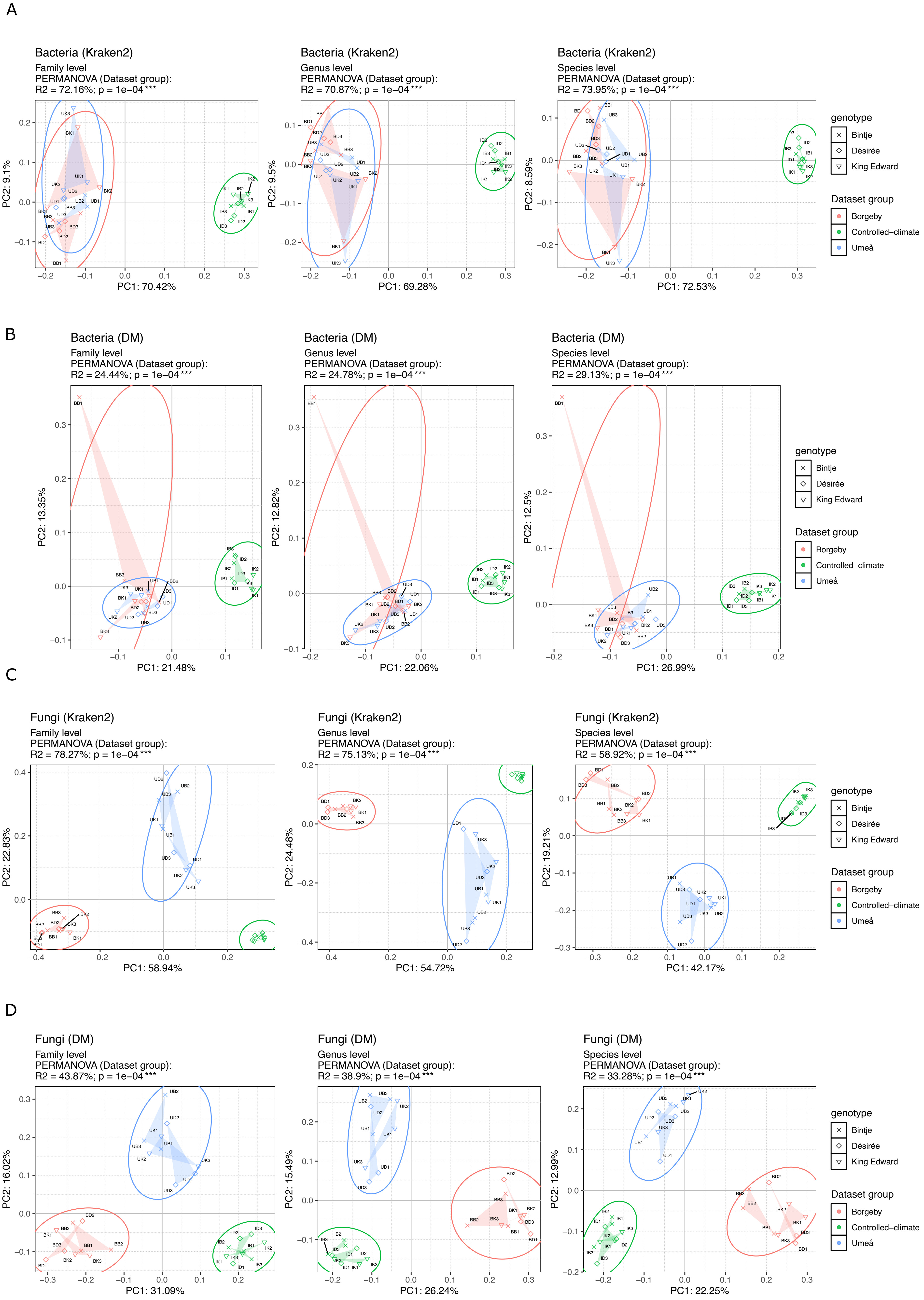


Figure S2. Exploratory PCA of bacterial and fungal community composition across potato datasets. (A) Kraken2 bacterial communities; (B) DM bacterial communities; (C) Kraken2 fungal communities; and (D) DM fungal communities. PCA was performed on Hellinger-transformed abundances of taxa overlapping between workflows at the family, genus, and species levels. Colours indicate dataset group (Borgeby, Umeå, or controlled-climate), and symbols indicate genotype. Outlines enclose samples from the same dataset group, and shaded polygons group samples by dataset group and genotype. PERMANOVA results for dataset group are shown in each panel. Asterisks indicate unadjusted P values below 0.05 (*), 0.01 (**), and 0.001 (***). Because library preparation differed between the controlled-climate and field datasets, this comparison is exploratory and cannot distinguish growing-condition effects from library-preparation effects.

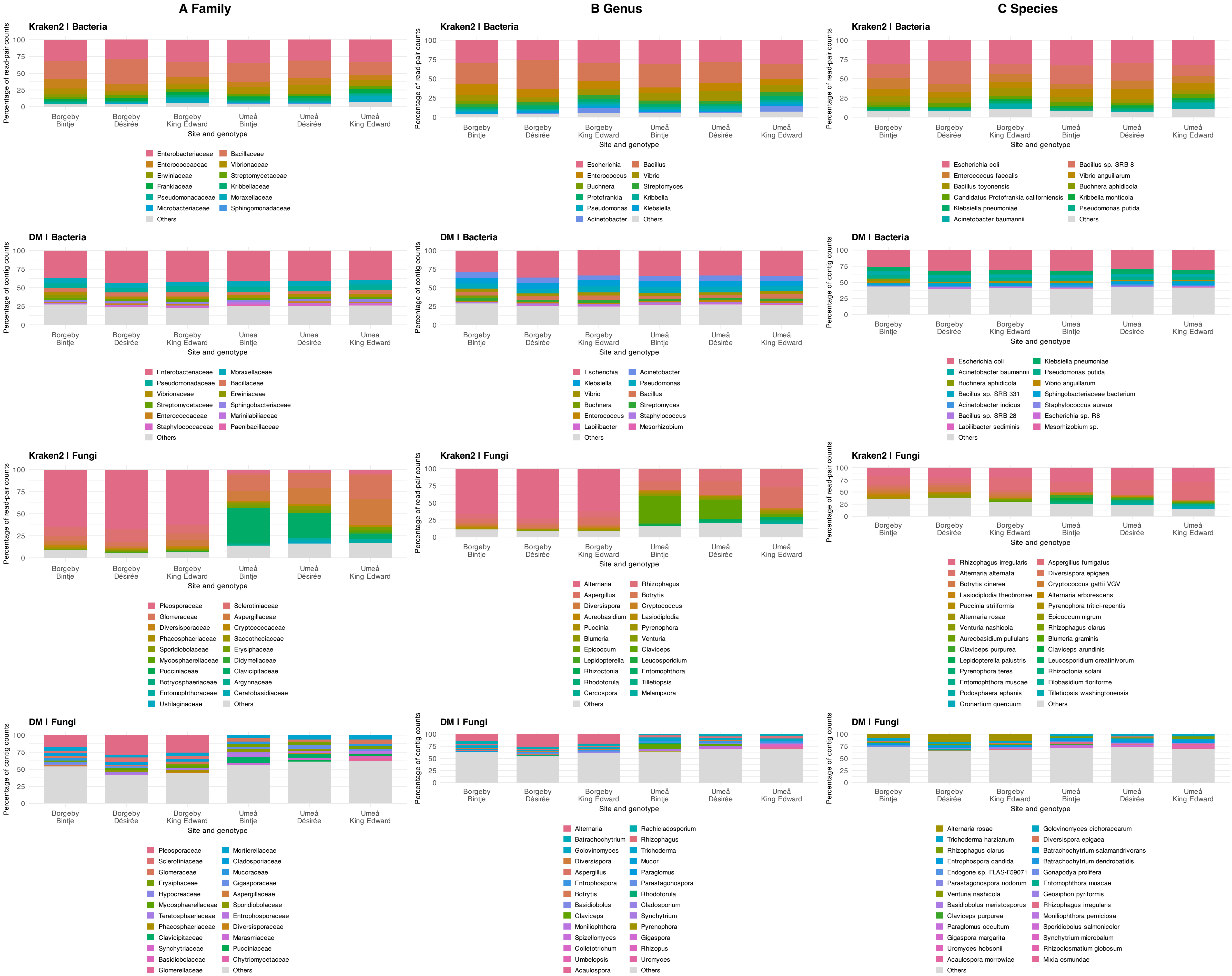


Figure S3. Highest-count bacterial and fungal taxa in field-grown potato. Panels show family (A), genus (B), and species (C). Each bar represents one site × cultivar group. For each group, microbial category, and taxonomic rank, up to ten taxa were selected by summing Kraken2 read-pair counts or DIAMOND–MEGAN6 (DM) contig counts across samples. Segments represent percentages of the total count for that bar. The remaining taxa are grouped as “Others”.

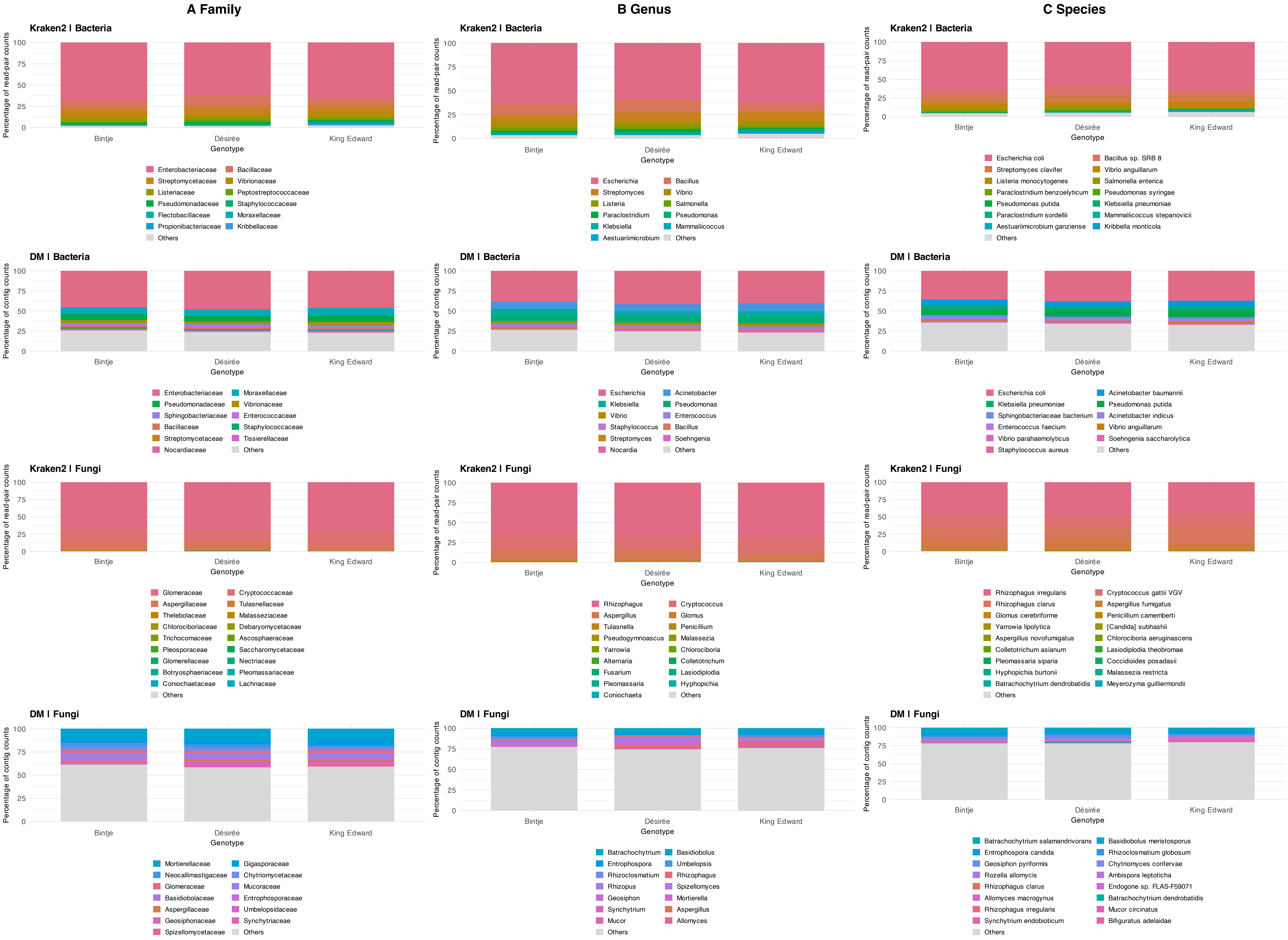


Figure S4. Highest-count bacterial and fungal taxa in controlled-climate potato. Panels show family (A), genus (B), and species (C). Each bar represents one cultivar. For each cultivar, microbial category, and taxonomic rank, up to ten taxa were selected by summing Kraken2 read-pair counts or DIAMOND–MEGAN6 (DM) contig counts across samples. Segments represent percentages of the total count for that bar. The remaining taxa are grouped as “Others”.

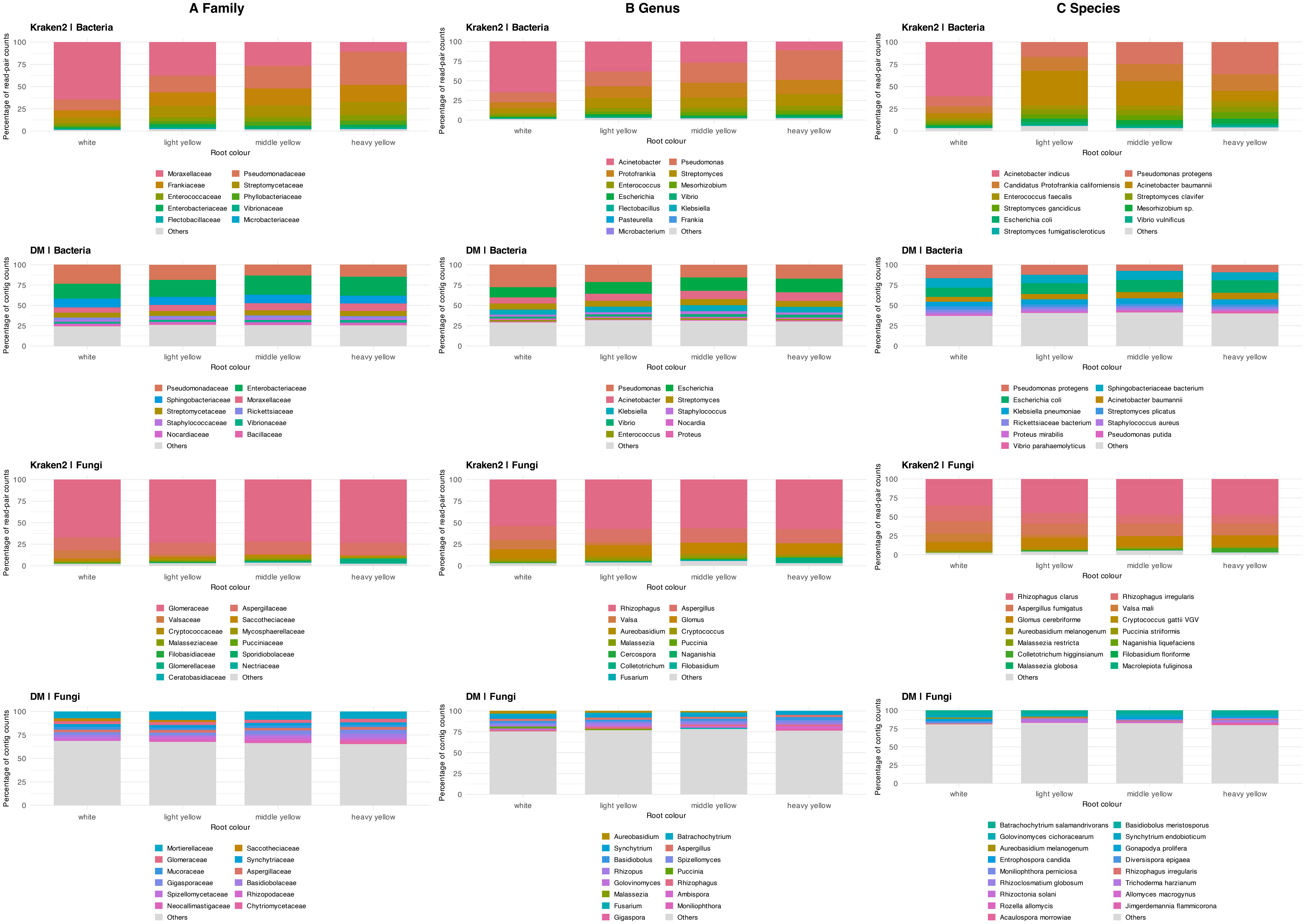


Figure S5. Highest-count bacterial and fungal taxa in cassava. Panels show family (A), genus (B), and species (C). Each bar represents one root-colour group. For each group, microbial category, and taxonomic rank, up to ten taxa were selected by summing Kraken2 read-pair counts or DIAMOND–MEGAN6 (DM) contig counts across samples. Segments represent percentages of the total count for that bar. The remaining taxa are grouped as “Others”.
