## Supplementary material for "Exploring RNA-seq data to assess the metatranscriptome of microbiomes of field crops": Table S1. Sample information and read processing statistics

### Table S1. Sample metadata and sequencing, filtering, and taxonomic classification output

#### Sample metadata

| Dataset | Sample ID | Plot label | Genotype code / cultivar | Site / condition | Time | Root colour |
|---|---|---|---|---|---|---|
| Field-grown potato | B160705Bintjep1-1 | BB1 | Bintje | Borgeby | | |
| Field-grown potato | B160705Bintjep1-2 | BB2 | Bintje | Borgeby | | |
| Field-grown potato | B160705Bintjep2-1 | BB3 | Bintje | Borgeby | | |
| Field-grown potato | B160705Dp1-1 | BD1 | Désirée | Borgeby | | |
| Field-grown potato | B160705DP1-2 | BD2 | Désirée | Borgeby | | |
| Field-grown potato | B160705Dp2-1 | BD3 | Désirée | Borgeby | | |
| Field-grown potato | B160705KEp1-1 | BK1 | King Edward | Borgeby | | |
| Field-grown potato | B160705KEp1-2 | BK2 | King Edward | Borgeby | | |
| Field-grown potato | B160705Kep2-1 | BK3 | King Edward | Borgeby | | |
| Field-grown potato | U160726Bintjep1-1 | UB1 | Bintje | Umeå | | |
| Field-grown potato | U160726Bintjep1-2 | UB2 | Bintje | Umeå | | |
| Field-grown potato | U160726Bintjep2-1 | UB3 | Bintje | Umeå | | |
| Field-grown potato | U160726Dp1-1 | UD1 | Désirée | Umeå | | |
| Field-grown potato | U160726Dp1-2 | UD2 | Désirée | Umeå | | |
| Field-grown potato | U160726Dp2-1 | UD3 | Désirée | Umeå | | |
| Field-grown potato | U160726KEp1-1 | UK1 | King Edward | Umeå | | |
| Field-grown potato | U160726KEp1-2 | UK2 | King Edward | Umeå | | |
| Field-grown potato | U160726KEp2-1 | UK3 | King Edward | Umeå | | |
| Controlled-climate potato | P18701_119 | P18701_119 | Bintje | control | 18h | |
| Controlled-climate potato | P18701_120 | P18701_120 | Bintje | control | 18h | |

| Dataset | Sample ID | Plot label | Genotype code / cultivar | Site / condition | Time | Root colour |
|---|---|---|---|---|---|---|
| Controlled-climate potato | P18701_121 | P18701_121 | Bintje | control | 18h | |
| Controlled-climate potato | P18701_131 | P18701_131 | Désirée | control | 18h | |
| Controlled-climate potato | P18701_132 | P18701_132 | Désirée | control | 18h | |
| Controlled-climate potato | P18701_133 | P18701_133 | Désirée | control | 18h | |
| Controlled-climate potato | P18701_137 | P18701_137 | King Edward | control | 18h | |
| Controlled-climate potato | P18701_138 | P18701_138 | King Edward | control | 18h | |
| Controlled-climate potato | P18701_139 | P18701_139 | King Edward | control | 18h | |
| Cassava | Ar1 | Ar1 | Ar | Root | | white |
| Cassava | Ar2 | Ar2 | Ar | Root | | white |
| Cassava | Ar3 | Ar3 | Ar | Root | | white |
| Cassava | Br1 | Br1 | Br | Root | | light yellow |
| Cassava | Br2 | Br2 | Br | Root | | light yellow |
| Cassava | Br3 | Br3 | Br | Root | | light yellow |
| Cassava | Cr1 | Cr1 | Cr | Root | | light yellow |
| Cassava | Cr2 | Cr2 | Cr | Root | | light yellow |
| Cassava | Cr3 | Cr3 | Cr | Root | | light yellow |
| Cassava | Dr1 | Dr1 | Dr | Root | | middle yellow |
| Cassava | Dr2 | Dr2 | Dr | Root | | middle yellow |
| Cassava | Dr3 | Dr3 | Dr | Root | | middle yellow |
| Cassava | Gr1 | Gr1 | Gr | Root | | middle yellow |

| Dataset | Sample ID | Plot label | Genotype code / cultivar | Site / condition | Time | Root colour |
|---|---|---|---|---|---|---|
| Cassava | Gr2 | Gr2 | Gr | Root | | middle yellow |
| Cassava | Gr3 | Gr3 | Gr | Root | | middle yellow |
| Cassava | Hr1 | Hr1 | Hr | Root | | light yellow |
| Cassava | Hr2 | Hr2 | Hr | Root | | light yellow |
| Cassava | Hr3 | Hr3 | Hr | Root | | light yellow |
| Cassava | Ir1 | Ir1 | Ir | Root | | middle yellow |
| Cassava | Ir2 | Ir2 | Ir | Root | | middle yellow |
| Cassava | Ir3 | Ir3 | Ir | Root | | middle yellow |
| Cassava | Jr1 | Jr1 | Jr | Root | | middle yellow |
| Cassava | Jr2 | Jr2 | Jr | Root | | middle yellow |
| Cassava | Jr3 | Jr3 | Jr | Root | | middle yellow |
| Cassava | Lr1 | Lr1 | Lr | Root | | heavy yellow |
| Cassava | Lr2 | Lr2 | Lr | Root | | heavy yellow |
| Cassava | Lr3 | Lr3 | Lr | Root | | heavy yellow |
| Cassava | Or1 | Or1 | Or | Root | | middle yellow |
| Cassava | Or2 | Or2 | Or | Root | | middle yellow |
| Cassava | Or3 | Or3 | Or | Root | | middle yellow |
| Cassava | Pr1 | Pr1 | Pr | Root | | white |
| Cassava | Pr2 | Pr2 | Pr | Root | | white |
| Cassava | Pr3 | Pr3 | Pr | Root | | white |
| Cassava | Rr1 | Rr1 | Rr | Root | | white |
| Cassava | Rr2 | Rr2 | Rr | Root | | white |
| Cassava | Rr3 | Rr3 | Rr | Root | | white |

### Table S1. Sample metadata and sequencing, filtering, and taxonomic classification output

#### Read processing

| Sample ID | Raw read pairs | Trimmed read pairs | STAR-unmapped read pairs | Final non-plant read pairs | Non-plant / trimmed |
|---|---|---|---|---|---|
| B160705Bintjep1-1 | 25,234,876 | 16,603,425 | 1,914,256 | 416,677 | 2.51% |
| B160705Bintjep1-2 | 27,945,269 | 18,528,298 | 3,415,153 | 498,955 | 2.69% |
| B160705Bintjep2-1 | 29,155,064 | 18,633,174 | 2,233,561 | 432,423 | 2.32% |
| B160705Dp1-1 | 31,036,018 | 18,725,729 | 1,892,025 | 480,697 | 2.57% |
| B160705DP1-2 | 31,164,523 | 20,809,777 | 2,010,069 | 466,294 | 2.24% |
| B160705Dp2-1 | 30,109,987 | 21,882,856 | 1,876,970 | 476,678 | 2.18% |
| B160705KEp1-1 | 30,640,765 | 22,354,082 | 2,059,598 | 595,192 | 2.66% |
| B160705KEp1-2 | 30,605,402 | 21,109,133 | 2,110,027 | 464,759 | 2.20% |
| B160705Kep2-1 | 33,702,397 | 21,249,652 | 1,825,063 | 504,001 | 2.37% |
| U160726Bintjep1-1 | 36,904,840 | 20,260,685 | 1,690,771 | 444,792 | 2.20% |
| U160726Bintjep1-2 | 30,978,512 | 22,925,035 | 1,923,605 | 460,263 | 2.01% |
| U160726Bintjep2-1 | 29,621,643 | 20,593,491 | 1,666,446 | 460,956 | 2.24% |
| U160726Dp1-1 | 21,817,857 | 15,009,044 | 2,409,739 | 366,938 | 2.44% |
| U160726Dp1-2 | 25,339,304 | 16,850,078 | 2,124,258 | 397,880 | 2.36% |
| U160726Dp2-1 | 47,233,606 | 33,259,428 | 3,425,484 | 722,906 | 2.17% |
| U160726KEp1-1 | 32,246,283 | 21,540,295 | 1,868,383 | 470,886 | 2.19% |
| U160726KEp1-2 | 28,540,596 | 17,631,673 | 1,649,476 | 403,435 | 2.29% |
| U160726KEp2-1 | 44,801,116 | 33,205,103 | 2,741,981 | 770,984 | 2.32% |
| P18701_119 | 21,254,317 | 16,287,322 | 1,593,298 | 799,793 | 4.91% |
| P18701_120 | 21,294,502 | 16,701,917 | 1,350,549 | 719,723 | 4.31% |
| P18701_121 | 26,385,573 | 21,041,408 | 1,412,566 | 816,971 | 3.88% |

| Sample ID | Raw read pairs | Trimmed read pairs | STAR-unmapped read pairs | Final non-plant read pairs | Non-plant / trimmed |
| --- | --- | --- | --- | --- | --- |
| P18701_131 | 24,080,003 | 19,247,867 | 1,264,492 | 748,286 | 3.89% |
| P18701_132 | 18,485,040 | 14,276,404 | 1,323,945 | 687,296 | 4.81% |
| P18701_133 | 26,429,492 | 20,898,018 | 1,184,854 | 772,248 | 3.70% |
| P18701_137 | 18,535,884 | 13,663,493 | 1,215,246 | 602,003 | 4.41% |
| P18701_138 | 19,630,126 | 14,085,079 | 1,418,633 | 664,506 | 4.72% |
| P18701_139 | 23,398,412 | 17,627,170 | 1,229,557 | 657,191 | 3.73% |
| Ar1 | 41,841,962 | 34,335,864 | 13,076,336 | 8,955,219 | 26.08% |
| Ar2 | 38,302,964 | 26,826,158 | 11,373,573 | 7,766,249 | 28.95% |
| Ar3 | 29,520,370 | 22,962,621 | 7,174,567 | 4,049,395 | 17.63% |
| Br1 | 44,445,666 | 32,111,960 | 8,532,657 | 3,855,542 | 12.01% |
| Br2 | 42,956,570 | 23,709,965 | 6,689,777 | 3,216,982 | 13.57% |
| Br3 | 37,455,991 | 24,888,741 | 7,209,177 | 3,336,865 | 13.41% |
| Cr1 | 33,034,503 | 19,988,448 | 5,707,320 | 2,856,662 | 14.29% |
| Cr2 | 45,005,739 | 27,347,272 | 7,506,104 | 3,895,503 | 14.24% |
| Cr3 | 27,047,490 | 18,100,836 | 4,877,862 | 2,555,675 | 14.12% |
| Dr1 | 51,891,076 | 33,324,716 | 10,025,548 | 4,562,787 | 13.69% |
| Dr2 | 32,566,642 | 22,865,001 | 5,895,020 | 3,085,100 | 13.49% |
| Dr3 | 26,831,714 | 17,927,923 | 4,740,045 | 2,161,426 | 12.06% |
| Gr1 | 40,698,869 | 30,285,520 | 6,963,728 | 3,419,946 | 11.29% |
| Gr2 | 31,276,478 | 18,901,363 | 4,552,876 | 2,170,943 | 11.49% |
| Gr3 | 37,834,295 | 26,258,553 | 6,703,077 | 3,154,069 | 12.01% |
| Hr1 | 24,130,052 | 17,238,043 | 4,002,405 | 2,505,299 | 14.53% |
| Hr2 | 32,760,695 | 21,072,520 | 4,622,016 | 2,310,193 | 10.96% |

| Sample ID | Raw read pairs | Trimmed read pairs | STAR-unmapped read pairs | Final non-plant read pairs | Non-plant / trimmed |
| --- | --- | --- | --- | --- | --- |
| Hr3 | 37,978,497 | 25,468,141 | 5,613,330 | 2,719,761 | 10.68% |
| Ir1 | 44,696,430 | 28,163,074 | 7,408,596 | 3,749,807 | 13.31% |
| Ir2 | 55,279,143 | 36,452,431 | 8,907,181 | 4,715,248 | 12.94% |
| Ir3 | 21,375,894 | 14,992,242 | 3,871,757 | 2,059,511 | 13.74% |
| Jr1 | 28,459,193 | 18,799,882 | 4,083,854 | 2,182,510 | 11.61% |
| Jr2 | 30,942,398 | 19,133,816 | 4,657,865 | 2,473,316 | 12.93% |
| Jr3 | 32,777,740 | 21,990,541 | 4,352,258 | 2,248,255 | 10.22% |
| Lr1 | 28,174,019 | 18,404,176 | 4,405,638 | 2,210,643 | 12.01% |
| Lr2 | 25,161,514 | 15,942,817 | 4,032,586 | 1,960,847 | 12.30% |
| Lr3 | 41,385,623 | 26,708,810 | 6,398,003 | 3,035,459 | 11.37% |
| Or1 | 31,928,969 | 22,245,258 | 5,084,524 | 2,332,606 | 10.49% |
| Or2 | 19,871,078 | 13,959,718 | 3,232,515 | 1,499,267 | 10.74% |
| Or3 | 38,518,352 | 22,910,340 | 5,396,363 | 2,510,175 | 10.96% |
| Pr1 | 31,624,527 | 20,832,992 | 6,169,239 | 2,932,251 | 14.08% |
| Pr2 | 28,411,973 | 18,845,771 | 5,700,667 | 2,541,751 | 13.49% |
| Pr3 | 32,073,586 | 21,057,953 | 6,779,507 | 3,056,319 | 14.51% |
| Rr1 | 32,784,637 | 23,222,571 | 6,397,200 | 2,753,947 | 11.86% |
| Rr2 | 42,022,511 | 25,827,870 | 7,342,878 | 3,257,228 | 12.61% |
| Rr3 | 25,573,251 | 15,733,642 | 4,456,930 | 2,042,983 | 12.98% |

### Table S1. Sample metadata and sequencing, filtering, and taxonomic classification output

#### Kraken2 classification

| Sample ID | Kraken2 bacterial pairs | Bacterial / non-plant | Kraken2 fungal pairs | Fungal / non-plant |
| --- | --- | --- | --- | --- |
| B160705Bintjep1-1 | 10,649 | 2.56% | 2,491 | 0.60% |
| B160705Bintjep1-2 | 12,195 | 2.44% | 2,054 | 0.41% |
| B160705Bintjep2-1 | 9,923 | 2.29% | 1,502 | 0.35% |
| B160705Dp1-1 | 9,942 | 2.07% | 2,949 | 0.61% |
| B160705DP1-2 | 9,513 | 2.04% | 2,353 | 0.50% |
| B160705Dp2-1 | 8,087 | 1.70% | 2,108 | 0.44% |
| B160705KEp1-1 | 12,692 | 2.13% | 3,242 | 0.54% |
| B160705KEp1-2 | 9,816 | 2.11% | 2,435 | 0.52% |
| B160705Kep2-1 | 11,477 | 2.28% | 1,868 | 0.37% |
| U160726Bintjep1-1 | 8,946 | 2.01% | 723 | 0.16% |
| U160726Bintjep1-2 | 8,465 | 1.84% | 1,283 | 0.28% |
| U160726Bintjep2-1 | 9,134 | 1.98% | 926 | 0.20% |
| U160726Dp1-1 | 8,016 | 2.18% | 563 | 0.15% |
| U160726Dp1-2 | 7,450 | 1.87% | 708 | 0.18% |
| U160726Dp2-1 | 14,572 | 2.02% | 1,263 | 0.17% |
| U160726KEp1-1 | 8,861 | 1.88% | 775 | 0.16% |
| U160726KEp1-2 | 8,671 | 2.15% | 736 | 0.18% |
| U160726KEp2-1 | 16,001 | 2.08% | 1,296 | 0.17% |
| P18701_119 | 50,771 | 6.35% | 16,368 | 2.05% |
| P18701_120 | 41,732 | 5.80% | 13,747 | 1.91% |
| P18701_121 | 46,477 | 5.69% | 17,858 | 2.19% |

| Sample ID | Kraken2 bacterial pairs | Bacterial / non-plant | Kraken2 fungal pairs | Fungal / non-plant |
| --- | --- | --- | --- | --- |
| P18701_131 | 35,511 | 4.75% | 12,205 | 1.63% |
| P18701_132 | 37,247 | 5.42% | 12,631 | 1.84% |
| P18701_133 | 40,408 | 5.23% | 17,083 | 2.21% |
| P18701_137 | 32,737 | 5.44% | 13,853 | 2.30% |
| P18701_138 | 36,226 | 5.45% | 11,905 | 1.79% |
| P18701_139 | 38,290 | 5.83% | 16,106 | 2.45% |
| Ar1 | 576,205 | 6.43% | 32,794 | 0.37% |
| Ar2 | 568,895 | 7.33% | 32,732 | 0.42% |
| Ar3 | 274,132 | 6.77% | 41,435 | 1.02% |
| Br1 | 155,119 | 4.02% | 45,806 | 1.19% |
| Br2 | 174,572 | 5.43% | 45,658 | 1.42% |
| Br3 | 152,400 | 4.57% | 40,363 | 1.21% |
| Cr1 | 100,053 | 3.50% | 20,257 | 0.71% |
| Cr2 | 144,888 | 3.72% | 32,700 | 0.84% |
| Cr3 | 95,706 | 3.74% | 18,574 | 0.73% |
| Dr1 | 206,135 | 4.52% | 31,907 | 0.70% |
| Dr2 | 389,367 | 12.62% | 33,908 | 1.10% |
| Dr3 | 113,947 | 5.27% | 20,525 | 0.95% |
| Gr1 | 164,364 | 4.81% | 31,044 | 0.91% |
| Gr2 | 88,356 | 4.07% | 17,774 | 0.82% |
| Gr3 | 129,152 | 4.09% | 27,784 | 0.88% |
| Hr1 | 461,727 | 18.43% | 57,070 | 2.28% |
| Hr2 | 84,914 | 3.68% | 22,129 | 0.96% |

| Sample ID | Kraken2 bacterial pairs | Bacterial / non-plant | Kraken2 fungal pairs | Fungal / non-plant |
| --- | --- | --- | --- | --- |
| Hr3 | 119,144 | 4.38% | 33,866 | 1.25% |
| Ir1 | 108,009 | 2.88% | 14,459 | 0.39% |
| Ir2 | 150,299 | 3.19% | 19,389 | 0.41% |
| Ir3 | 60,397 | 2.93% | 7,526 | 0.37% |
| Jr1 | 87,938 | 4.03% | 16,477 | 0.75% |
| Jr2 | 87,766 | 3.55% | 16,183 | 0.65% |
| Jr3 | 82,107 | 3.65% | 13,764 | 0.61% |
| Lr1 | 87,949 | 3.98% | 16,088 | 0.73% |
| Lr2 | 66,824 | 3.41% | 14,081 | 0.72% |
| Lr3 | 115,778 | 3.81% | 23,967 | 0.79% |
| Or1 | 108,636 | 4.66% | 22,140 | 0.95% |
| Or2 | 73,633 | 4.91% | 16,422 | 1.10% |
| Or3 | 118,928 | 4.74% | 26,069 | 1.04% |
| Pr1 | 185,980 | 6.34% | 48,721 | 1.66% |
| Pr2 | 99,381 | 3.91% | 15,359 | 0.60% |
| Pr3 | 169,159 | 5.53% | 36,387 | 1.19% |
| Rr1 | 101,739 | 3.69% | 18,696 | 0.68% |
| Rr2 | 116,667 | 3.58% | 24,067 | 0.74% |
| Rr3 | 106,583 | 5.22% | 22,729 | 1.11% |

### Table S1. Sample metadata and sequencing, filtering, and taxonomic classification output

#### Trinity assembly and DM classification

| Sample ID | Assembled contigs | DM bacterial contigs | Bacterial / assembled | DM fungal contigs | Fungal / assembled |
| --- | --- | --- | --- | --- | --- |
| B160705Bintjep1-1 | 19,042 | 989 | 5.19% | 459 | 2.41% |
| B160705Bintjep1-2 | 19,802 | 970 | 4.90% | 429 | 2.17% |
| B160705Bintjep2-1 | 16,137 | 703 | 4.36% | 272 | 1.69% |
| B160705Dp1-1 | 23,145 | 833 | 3.60% | 496 | 2.14% |
| B160705DP1-2 | 21,286 | 785 | 3.69% | 344 | 1.62% |
| B160705Dp2-1 | 19,534 | 680 | 3.48% | 341 | 1.75% |
| B160705KEp1-1 | 20,144 | 799 | 3.97% | 329 | 1.63% |
| B160705KEp1-2 | 19,685 | 804 | 4.08% | 333 | 1.69% |
| B160705Kep2-1 | 16,829 | 679 | 4.03% | 305 | 1.81% |
| U160726Bintjep1-1 | 16,020 | 636 | 3.97% | 173 | 1.08% |
| U160726Bintjep1-2 | 17,295 | 662 | 3.83% | 189 | 1.09% |
| U160726Bintjep2-1 | 19,971 | 808 | 4.05% | 182 | 0.91% |
| U160726Dp1-1 | 16,440 | 768 | 4.67% | 218 | 1.33% |
| U160726Dp1-2 | 17,872 | 778 | 4.35% | 244 | 1.37% |
| U160726Dp2-1 | 30,532 | 1,252 | 4.10% | 396 | 1.30% |
| U160726KEp1-1 | 19,599 | 799 | 4.08% | 202 | 1.03% |
| U160726KEp1-2 | 16,781 | 734 | 4.37% | 187 | 1.11% |
| U160726KEp2-1 | 25,878 | 1,030 | 3.98% | 301 | 1.16% |
| P18701_119 | 40,356 | 1,796 | 4.45% | 1,011 | 2.51% |
| P18701_120 | 36,405 | 1,562 | 4.29% | 774 | 2.13% |
| P18701_121 | 37,142 | 1,563 | 4.21% | 630 | 1.70% |

| Sample ID | Assembled contigs | DM bacterial contigs | Bacterial / assembled | DM fungal contigs | Fungal / assembled |
| --- | --- | --- | --- | --- | --- |
| P18701_131 | 36,416 | 1,513 | 4.15% | 757 | 2.08% |
| P18701_132 | 37,000 | 1,640 | 4.43% | 945 | 2.55% |
| P18701_133 | 35,767 | 1,388 | 3.88% | 673 | 1.88% |
| P18701_137 | 33,110 | 1,472 | 4.45% | 799 | 2.41% |
| P18701_138 | 37,270 | 1,679 | 4.50% | 884 | 2.37% |
| P18701_139 | 35,074 | 1,523 | 4.34% | 848 | 2.42% |
| Ar1 | 21,605 | 1,796 | 8.31% | 509 | 2.36% |
| Ar2 | 31,657 | 2,186 | 6.91% | 864 | 2.73% |
| Ar3 | 24,776 | 2,353 | 9.50% | 365 | 1.47% |
| Br1 | 25,369 | 1,749 | 6.89% | 689 | 2.72% |
| Br2 | 24,860 | 1,979 | 7.96% | 520 | 2.09% |
| Br3 | 31,628 | 2,316 | 7.32% | 824 | 2.61% |
| Cr1 | 26,744 | 1,805 | 6.75% | 877 | 3.28% |
| Cr2 | 27,144 | 1,796 | 6.62% | 690 | 2.54% |
| Cr3 | 22,246 | 1,466 | 6.59% | 592 | 2.66% |
| Dr1 | 44,231 | 2,439 | 5.51% | 1,132 | 2.56% |
| Dr2 | 19,716 | 1,540 | 7.81% | 478 | 2.42% |
| Dr3 | 16,432 | 1,187 | 7.22% | 326 | 1.98% |
| Gr1 | 26,087 | 2,103 | 8.06% | 742 | 2.84% |
| Gr2 | 26,724 | 1,658 | 6.20% | 724 | 2.71% |
| Gr3 | 32,590 | 2,144 | 6.58% | 898 | 2.76% |
| Hr1 | 19,066 | 2,156 | 11.31% | 521 | 2.73% |
| Hr2 | 25,873 | 1,684 | 6.51% | 762 | 2.95% |

| Sample ID | Assembled contigs | DM bacterial contigs | Bacterial / assembled | DM fungal contigs | Fungal / assembled |
| --- | --- | --- | --- | --- | --- |
| Hr3 | 25,069 | 1,859 | 7.42% | 686 | 2.74% |
| Ir1 | 40,975 | 2,053 | 5.01% | 1,176 | 2.87% |
| Ir2 | 46,595 | 2,660 | 5.71% | 1,266 | 2.72% |
| Ir3 | 30,089 | 1,760 | 5.85% | 910 | 3.02% |
| Jr1 | 31,521 | 2,078 | 6.59% | 907 | 2.88% |
| Jr2 | 33,868 | 1,814 | 5.36% | 968 | 2.86% |
| Jr3 | 36,151 | 2,122 | 5.87% | 1,139 | 3.15% |
| Lr1 | 24,175 | 1,487 | 6.15% | 704 | 2.91% |
| Lr2 | 22,432 | 1,412 | 6.29% | 695 | 3.10% |
| Lr3 | 28,466 | 1,719 | 6.04% | 665 | 2.34% |
| Or1 | 21,490 | 1,340 | 6.24% | 517 | 2.41% |
| Or2 | 16,700 | 1,075 | 6.44% | 397 | 2.38% |
| Or3 | 18,754 | 1,279 | 6.82% | 578 | 3.08% |
| Pr1 | 26,320 | 2,618 | 9.95% | 569 | 2.16% |
| Pr2 | 27,779 | 1,726 | 6.21% | 795 | 2.86% |
| Pr3 | 29,648 | 2,503 | 8.44% | 900 | 3.04% |
| Rr1 | 22,384 | 1,482 | 6.62% | 515 | 2.30% |
| Rr2 | 25,075 | 1,584 | 6.32% | 621 | 2.48% |
| Rr3 | 20,582 | 1,589 | 7.72% | 527 | 2.56% |

Table S1. Sample-level read processing and taxonomic classification counts. Processing and classification counts are reported for individual samples across the three datasets.
