## Supplementary material for "Exploring RNA-seq data to assess the metatranscriptome of microbiomes of field crops": Table S2. Secondary alignment against plant proteins

### Table S2. Secondary alignment of STAR-unmapped reads against Swiss-Prot Viridiplantae proteins

| Samples | | STAR-unmapped reads (mate1 + mate2) | Reads with Viridiplantae hits (mate1 + mate2) | Viridiplantae-hit reads (%) |
| --- | --- | --- | --- | --- |
| Field-grown potato | BB1 | 3,828,512 | 2,676,146 | 69.90% |
| Field-grown potato | BB2 | 6,830,306 | 4,925,214 | 72.11% |
| Field-grown potato | BB3 | 4,467,122 | 3,207,251 | 71.80% |
| Field-grown potato | BD1 | 3,784,050 | 2,594,606 | 68.57% |
| Field-grown potato | BD2 | 4,020,138 | 2,857,336 | 71.08% |
| Field-grown potato | BD3 | 3,753,940 | 2,592,416 | 69.06% |
| Field-grown potato | BK1 | 4,119,196 | 2,681,435 | 65.10% |
| Field-grown potato | BK2 | 4,220,054 | 3,024,619 | 71.67% |
| Field-grown potato | BK3 | 3,650,126 | 2,469,277 | 67.65% |
| Field-grown potato | UB1 | 3,381,542 | 2,390,178 | 70.68% |
| Field-grown potato | UB2 | 3,847,210 | 2,707,613 | 70.38% |
| Field-grown potato | UB3 | 3,332,892 | 2,231,055 | 66.94% |
| Field-grown potato | UD1 | 4,819,478 | 3,497,007 | 72.56% |
| Field-grown potato | UD2 | 4,248,516 | 3,051,344 | 71.82% |
| Field-grown potato | UD3 | 6,850,968 | 4,848,350 | 70.77% |
| Field-grown potato | UK1 | 3,736,766 | 2,584,239 | 69.16% |
| Field-grown potato | UK2 | 3,298,952 | 2,304,820 | 69.87% |
| Field-grown potato | UK3 | 5,483,962 | 3,582,429 | 65.33% |
| Field-grown potato | Total across samples | 77,673,730 | 54,225,335 | 69.81% |
| Controlled-climate potato | P18701_119 | 3,186,596 | 1,134,199 | 35.59% |
| Controlled-climate potato | P18701_120 | 2,701,098 | 923,423 | 34.19% |
| Controlled-climate potato | P18701_121 | 2,825,132 | 910,202 | 32.22% |
| Controlled-climate potato | P18701_131 | 2,528,984 | 781,513 | 30.90% |
| Controlled-climate potato | P18701_132 | 2,647,890 | 919,154 | 34.71% |

| Samples | | STAR-unmapped reads (mate1 + mate2) | Reads with Viridiplantae hits (mate1 + mate2) | Viridiplantae-hit reads (%) |
| --- | --- | --- | --- | --- |
| Controlled-climate potato | P18701_133 | 2,369,708 | 655,336 | 27.65% |
| Controlled-climate potato | P18701_137 | 2,430,492 | 909,298 | 37.41% |
| Controlled-climate potato | P18701_138 | 2,837,266 | 1,095,963 | 38.63% |
| Controlled-climate potato | P18701_139 | 2,459,114 | 860,746 | 35.00% |
| Controlled-climate potato | Total across samples | 23,986,280 | 8,189,834 | 34.14% |
| Cassava | Ar1 | 26,152,672 | 7,469,378 | 28.56% |
| Cassava | Ar2 | 22,747,146 | 5,953,671 | 26.17% |
| Cassava | Ar3 | 14,349,134 | 5,697,106 | 39.70% |
| Cassava | Br1 | 17,065,314 | 8,537,123 | 50.03% |
| Cassava | Br2 | 13,379,554 | 6,243,335 | 46.66% |
| Cassava | Br3 | 14,418,354 | 6,601,026 | 45.78% |
| Cassava | Cr1 | 11,414,640 | 4,841,483 | 42.41% |
| Cassava | Cr2 | 15,012,208 | 6,489,235 | 43.23% |
| Cassava | Cr3 | 9,755,724 | 4,125,606 | 42.29% |
| Cassava | Dr1 | 20,051,096 | 9,535,290 | 47.55% |
| Cassava | Dr2 | 11,790,040 | 5,005,278 | 42.45% |
| Cassava | Dr3 | 9,480,090 | 4,711,694 | 49.70% |
| Cassava | Gr1 | 13,927,456 | 6,358,360 | 45.65% |
| Cassava | Gr2 | 9,105,752 | 4,176,456 | 45.87% |
| Cassava | Gr3 | 13,406,154 | 6,075,666 | 45.32% |
| Cassava | Hr1 | 8,004,810 | 2,642,215 | 33.01% |
| Cassava | Hr2 | 9,244,032 | 3,985,101 | 43.11% |
| Cassava | Hr3 | 11,226,660 | 5,312,026 | 47.32% |
| Cassava | Ir1 | 14,817,192 | 6,217,706 | 41.96% |
| Cassava | Ir2 | 17,814,362 | 7,093,133 | 39.82% |
| Cassava | Ir3 | 7,743,514 | 2,866,499 | 37.02% |

| Samples | | STAR-unmapped reads (mate1 + mate2) | Reads with Viridiplantae hits (mate1 + mate2) | Viridiplantae-hit reads (%) |
| --- | --- | --- | --- | --- |
| Cassava | Jr1 | 8,167,708 | 3,249,171 | 39.78% |
| Cassava | Jr2 | 9,315,730 | 3,756,912 | 40.33% |
| Cassava | Jr3 | 8,704,516 | 3,443,900 | 39.56% |
| Cassava | Lr1 | 8,811,276 | 3,797,477 | 43.10% |
| Cassava | Lr2 | 8,065,172 | 3,542,712 | 43.93% |
| Cassava | Lr3 | 12,796,006 | 6,162,960 | 48.16% |
| Cassava | Or1 | 10,169,048 | 4,907,150 | 48.26% |
| Cassava | Or2 | 6,465,030 | 3,098,962 | 47.93% |
| Cassava | Or3 | 10,792,726 | 5,300,276 | 49.11% |
| Cassava | Pr1 | 12,338,478 | 5,820,490 | 47.17% |
| Cassava | Pr2 | 11,401,334 | 5,436,957 | 47.69% |
| Cassava | Pr3 | 13,559,014 | 6,626,973 | 48.88% |
| Cassava | Rr1 | 12,794,400 | 6,643,184 | 51.92% |
| Cassava | Rr2 | 14,685,756 | 7,505,053 | 51.10% |
| Cassava | Rr3 | 8,913,860 | 4,292,562 | 48.16% |
| Cassava | Total across samples | 447,885,958 | 193,522,126 | 43.21% |

Table S2. Secondary alignment of STAR-unmapped reads against Swiss-Prot Viridiplantae proteins. Counts represent individual reads from mate 1 and mate 2, not read pairs. Each query read was counted once regardless of the number of protein hits. Percentages were calculated relative to STAR-unmapped reads.

Counts represent individual reads from mate 1 and mate 2, not read pairs. Each read was counted once, regardless of the number of protein hits.

Viridiplantae-hit reads (%) = reads with at least one Viridiplantae hit / STAR-unmapped reads × 100.

For the “Total across samples” row, counts were summed across samples, and the percentage was calculated from these totals.

These values describe Viridiplantae-hit reads; they do not measure the percentage of read pairs removed after plant filtering and paired-read synchronization.
