## Supplementary material for "Exploring RNA-seq data to assess the metatranscriptome of microbiomes of field crops": Table S3. Taxonomic detection and overlap between workflows

### Table S3. Taxa detected by Kraken2 and DIAMOND–MEGAN6, shared taxa, and workflow-exclusive taxa at the family, genus, and species levels.

| Dataset | Microorganism | Taxonomic rank | Kraken2 (total) | DM (total) | Shared taxa | Kraken2 only | DM only |
|---|---|---|---|---|---|---|---|
| Cassava | Bacteria | Family | 306 | 364 | 229 | 77 | 135 |
| | | Genus | 780 | 900 | 430 | 350 | 470 |
| | | Species | 1,880 | 2,043 | 581 | 1,299 | 1,462 |
| | Fungi | Family | 173 | 273 | 161 | 12 | 112 |
| | | Genus | 265 | 518 | 230 | 35 | 288 |
| | | Species | 393 | 907 | 265 | 128 | 642 |
| Field-grown potato | Bacteria | Family | 151 | 244 | 101 | 50 | 143 |
| | | Genus | 237 | 432 | 118 | 119 | 314 |
| | | Species | 372 | 745 | 124 | 248 | 621 |
| | Fungi | Family | 98 | 216 | 80 | 18 | 136 |
| | | Genus | 136 | 336 | 92 | 44 | 244 |
| | | Species | 187 | 462 | 88 | 99 | 374 |
| Controlled-climate potato | Bacteria | Family | 72 | 264 | 63 | 9 | 201 |
| | | Genus | 93 | 492 | 64 | 29 | 428 |
| | | Species | 112 | 854 | 62 | 50 | 792 |
| | Fungi | Family | 31 | 219 | 26 | 5 | 193 |
| | | Genus | 37 | 361 | 28 | 9 | 333 |
| | | Species | 36 | 512 | 19 | 17 | 493 |

Table S3. Taxonomic detection and overlap between Kraken2 and DIAMOND-MEGAN6. Numbers of bacterial and fungal taxa detected by each workflow and their dataset-level overlap are reported at the family, genus, and species levels.

DM: DIAMOND–MEGAN6. Total counts include shared taxa; workflow-exclusive counts equal total minus shared.

Each value is the number of distinct taxa detected in at least one sample of the dataset, not a read or contig count.

Shared taxa are the dataset-level intersection of normalized taxon names; outer quotes were removed and underscores replaced with spaces.
