## Supplementary material for "Exploring RNA-seq data to assess the metatranscriptome of microbiomes of field crops": Table S4. Taxon-detection benchmarking using simulated RNA-seq data

### Table S4A. Dataset-level mock RNA-seq benchmarking

Main analysis. Taxa detected across the six samples were combined within each workflow before identifying overlapping taxa.

| Community | taxonomic level | Result set | Known taxa | TP | FP | FN | Precision | Recall | F1 |
|---|---|---|---|---|---|---|---|---|---|
| Combined | family | Kraken2 | 28 | 27 | 47 | 1 | 36.49% | 96.43% | 0.529 |
| Combined | family | DIAMOND–MEGAN6 | 28 | 25 | 4 | 3 | 86.21% | 89.29% | 0.877 |
| Combined | family | Dataset-level intersection | 28 | 24 | 2 | 4 | 92.31% | 85.71% | 0.889 |
| Combined | genus | Kraken2 | 29 | 29 | 83 | 0 | 25.89% | 100.00% | 0.411 |
| Combined | genus | DIAMOND–MEGAN6 | 29 | 29 | 9 | 0 | 76.32% | 100.00% | 0.866 |
| Combined | genus | Dataset-level intersection | 29 | 29 | 6 | 0 | 82.86% | 100.00% | 0.906 |
| Combined | species | Kraken2 | 30 | 30 | 211 | 0 | 12.45% | 100.00% | 0.221 |
| Combined | species | DIAMOND–MEGAN6 | 30 | 30 | 37 | 0 | 44.78% | 100.00% | 0.619 |
| Combined | species | Dataset-level intersection | 30 | 30 | 18 | 0 | 62.50% | 100.00% | 0.769 |
| Bacteria | family | Kraken2 | 20 | 19 | 33 | 1 | 36.54% | 95.00% | 0.528 |
| Bacteria | family | DIAMOND–MEGAN6 | 20 | 18 | 4 | 2 | 81.82% | 90.00% | 0.857 |
| Bacteria | family | Dataset-level intersection | 20 | 17 | 2 | 3 | 89.47% | 85.00% | 0.872 |
| Bacteria | genus | Kraken2 | 21 | 21 | 58 | 0 | 26.58% | 100.00% | 0.420 |
| Bacteria | genus | DIAMOND–MEGAN6 | 21 | 21 | 7 | 0 | 75.00% | 100.00% | 0.857 |
| Bacteria | genus | Dataset-level intersection | 21 | 21 | 5 | 0 | 80.77% | 100.00% | 0.894 |
| Bacteria | species | Kraken2 | 22 | 22 | 150 | 0 | 12.79% | 100.00% | 0.227 |
| Bacteria | species | DIAMOND–MEGAN6 | 22 | 22 | 31 | 0 | 41.51% | 100.00% | 0.587 |
| Bacteria | species | Dataset-level intersection | 22 | 22 | 13 | 0 | 62.86% | 100.00% | 0.772 |
| Fungi | family | Kraken2 | 8 | 8 | 14 | 0 | 36.36% | 100.00% | 0.533 |
| Fungi | family | DIAMOND–MEGAN6 | 8 | 7 | 0 | 1 | 100.00% | 87.50% | 0.933 |
| Fungi | family | Dataset-level intersection | 8 | 7 | 0 | 1 | 100.00% | 87.50% | 0.933 |
| Fungi | genus | Kraken2 | 8 | 8 | 25 | 0 | 24.24% | 100.00% | 0.390 |
| Fungi | genus | DIAMOND–MEGAN6 | 8 | 8 | 2 | 0 | 80.00% | 100.00% | 0.889 |
| Fungi | genus | Dataset-level intersection | 8 | 8 | 1 | 0 | 88.89% | 100.00% | 0.941 |
| Fungi | species | Kraken2 | 8 | 8 | 61 | 0 | 11.59% | 100.00% | 0.208 |
| Fungi | species | DIAMOND–MEGAN6 | 8 | 8 | 6 | 0 | 57.14% | 100.00% | 0.727 |
| Fungi | species | Dataset-level intersection | 8 | 8 | 5 | 0 | 61.54% | 100.00% | 0.762 |

Table S4. Taxon-detection benchmarking using simulated RNA-seq data. (A) Dataset-level analysis, with overlapping taxa defined by detections across all six samples within each workflow, not necessarily in the same sample. (B) Within-sample analysis, with overlapping taxa identified separately for each sample. Results are reported for combined bacterial and fungal taxa and for each group separately at the family, genus, and species levels. TP, FP, and FN represent detected source taxa, detected non-source taxa, and undetected source taxa, respectively. Overlap was determined from taxon labels before synonym reconciliation; differences in taxonomy and nomenclature may affect family-level scores. Sample identifiers indicate microbial expression profile and nominal host-read-pair proportion (0%, 0.5%, or 5%).

### Table S4B. Within-sample mock RNA-seq benchmarking

Supporting analysis. Each mock sample was evaluated separately.

| Sample | Community | Rank | Result set | Known taxa | TP | FP | FN | Precision | Recall | F1 |
|---|---|---|---|---|---|---|---|---|---|---|
| profile1_contam0 | Combined | family | Kraken2 | 28 | 27 | 28 | 1 | 49.09% | 96.43% | 0.651 |
| profile1_contam0 | Combined | family | DIAMOND–MEGAN6 | 28 | 25 | 3 | 3 | 89.29% | 89.29% | 0.893 |
| profile1_contam0 | Combined | family | Within-sample intersection | 28 | 24 | 1 | 4 | 96.00% | 85.71% | 0.906 |
| profile1_contam0 | Combined | genus | Kraken2 | 29 | 29 | 52 | 0 | 35.80% | 100.00% | 0.527 |
| profile1_contam0 | Combined | genus | DIAMOND–MEGAN6 | 29 | 29 | 7 | 0 | 80.56% | 100.00% | 0.892 |
| profile1_contam0 | Combined | genus | Within-sample intersection | 29 | 29 | 4 | 0 | 87.88% | 100.00% | 0.935 |
| profile1_contam0 | Combined | species | Kraken2 | 30 | 30 | 132 | 0 | 18.52% | 100.00% | 0.312 |
| profile1_contam0 | Combined | species | DIAMOND–MEGAN6 | 30 | 30 | 27 | 0 | 52.63% | 100.00% | 0.690 |
| profile1_contam0 | Combined | species | Within-sample intersection | 30 | 30 | 10 | 0 | 75.00% | 100.00% | 0.857 |
| profile1_contam0 | Bacteria | family | Kraken2 | 20 | 19 | 23 | 1 | 45.24% | 95.00% | 0.613 |
| profile1_contam0 | Bacteria | family | DIAMOND–MEGAN6 | 20 | 18 | 3 | 2 | 85.71% | 90.00% | 0.878 |
| profile1_contam0 | Bacteria | family | Within-sample intersection | 20 | 17 | 1 | 3 | 94.44% | 85.00% | 0.895 |
| profile1_contam0 | Bacteria | genus | Kraken2 | 21 | 21 | 39 | 0 | 35.00% | 100.00% | 0.519 |
| profile1_contam0 | Bacteria | genus | DIAMOND–MEGAN6 | 21 | 21 | 5 | 0 | 80.77% | 100.00% | 0.894 |
| profile1_contam0 | Bacteria | genus | Within-sample intersection | 21 | 21 | 3 | 0 | 87.50% | 100.00% | 0.933 |
| profile1_contam0 | Bacteria | species | Kraken2 | 22 | 22 | 93 | 0 | 19.13% | 100.00% | 0.321 |
| profile1_contam0 | Bacteria | species | DIAMOND–MEGAN6 | 22 | 22 | 22 | 0 | 50.00% | 100.00% | 0.667 |
| profile1_contam0 | Bacteria | species | Within-sample intersection | 22 | 22 | 6 | 0 | 78.57% | 100.00% | 0.880 |
| profile1_contam0 | Fungi | family | Kraken2 | 8 | 8 | 5 | 0 | 61.54% | 100.00% | 0.762 |
| profile1_contam0 | Fungi | family | DIAMOND–MEGAN6 | 8 | 7 | 0 | 1 | 100.00% | 87.50% | 0.933 |
| profile1_contam0 | Fungi | family | Within-sample intersection | 8 | 7 | 0 | 1 | 100.00% | 87.50% | 0.933 |
| profile1_contam0 | Fungi | genus | Kraken2 | 8 | 8 | 13 | 0 | 38.10% | 100.00% | 0.552 |
| profile1_contam0 | Fungi | genus | DIAMOND–MEGAN6 | 8 | 8 | 2 | 0 | 80.00% | 100.00% | 0.889 |
| profile1_contam0 | Fungi | genus | Within-sample intersection | 8 | 8 | 1 | 0 | 88.89% | 100.00% | 0.941 |
| profile1_contam0 | Fungi | species | Kraken2 | 8 | 8 | 39 | 0 | 17.02% | 100.00% | 0.291 |
| profile1_contam0 | Fungi | species | DIAMOND–MEGAN6 | 8 | 8 | 5 | 0 | 61.54% | 100.00% | 0.762 |
| profile1_contam0 | Fungi | species | Within-sample intersection | 8 | 8 | 4 | 0 | 66.67% | 100.00% | 0.800 |
| profile1_contam0.5 | Combined | family | Kraken2 | 28 | 27 | 34 | 1 | 44.26% | 96.43% | 0.607 |
| profile1_contam0.5 | Combined | family | DIAMOND–MEGAN6 | 28 | 25 | 3 | 3 | 89.29% | 89.29% | 0.893 |
| profile1_contam0.5 | Combined | family | Within-sample intersection | 28 | 24 | 1 | 4 | 96.00% | 85.71% | 0.906 |
| profile1_contam0.5 | Combined | genus | Kraken2 | 29 | 29 | 55 | 0 | 34.52% | 100.00% | 0.513 |
| profile1_contam0.5 | Combined | genus | DIAMOND–MEGAN6 | 29 | 29 | 7 | 0 | 80.56% | 100.00% | 0.892 |
| profile1_contam0.5 | Combined | genus | Within-sample intersection | 29 | 29 | 3 | 0 | 90.62% | 100.00% | 0.951 |
| profile1_contam0.5 | Combined | species | Kraken2 | 30 | 30 | 129 | 0 | 18.87% | 100.00% | 0.317 |
| profile1_contam0.5 | Combined | species | DIAMOND–MEGAN6 | 30 | 30 | 29 | 0 | 50.85% | 100.00% | 0.674 |
| profile1_contam0.5 | Combined | species | Within-sample intersection | 30 | 30 | 14 | 0 | 68.18% | 100.00% | 0.811 |
| profile1_contam0.5 | Bacteria | family | Kraken2 | 20 | 19 | 26 | 1 | 42.22% | 95.00% | 0.585 |
| profile1_contam0.5 | Bacteria | family | DIAMOND–MEGAN6 | 20 | 18 | 3 | 2 | 85.71% | 90.00% | 0.878 |
| profile1_contam0.5 | Bacteria | family | Within-sample intersection | 20 | 17 | 1 | 3 | 94.44% | 85.00% | 0.895 |
| profile1_contam0.5 | Bacteria | genus | Kraken2 | 21 | 21 | 40 | 0 | 34.43% | 100.00% | 0.512 |
| profile1_contam0.5 | Bacteria | genus | DIAMOND–MEGAN6 | 21 | 21 | 6 | 0 | 77.78% | 100.00% | 0.875 |
| profile1_contam0.5 | Bacteria | genus | Within-sample intersection | 21 | 21 | 2 | 0 | 91.30% | 100.00% | 0.955 |
| profile1_contam0.5 | Bacteria | species | Kraken2 | 22 | 22 | 93 | 0 | 19.13% | 100.00% | 0.321 |
| profile1_contam0.5 | Bacteria | species | DIAMOND–MEGAN6 | 22 | 22 | 23 | 0 | 48.89% | 100.00% | 0.657 |
| profile1_contam0.5 | Bacteria | species | Within-sample intersection | 22 | 22 | 9 | 0 | 70.97% | 100.00% | 0.830 |
| profile1_contam0.5 | Fungi | family | Kraken2 | 8 | 8 | 8 | 0 | 50.00% | 100.00% | 0.667 |
| profile1_contam0.5 | Fungi | family | DIAMOND–MEGAN6 | 8 | 7 | 0 | 1 | 100.00% | 87.50% | 0.933 |
| profile1_contam0.5 | Fungi | family | Within-sample intersection | 8 | 7 | 0 | 1 | 100.00% | 87.50% | 0.933 |
| profile1_contam0.5 | Fungi | genus | Kraken2 | 8 | 8 | 15 | 0 | 34.78% | 100.00% | 0.516 |
| profile1_contam0.5 | Fungi | genus | DIAMOND–MEGAN6 | 8 | 8 | 1 | 0 | 88.89% | 100.00% | 0.941 |

| Sample | Community | Rank | Result set | Known taxa | TP | FP | FN | Precision | Recall | F1 |
|---|---|---|---|---|---|---|---|---|---|---|
| profile1_contam0.5 | Fungi | genus | Within-sample intersection | 8 | 8 | 1 | 0 | 88.89% | 100.00% | 0.941 |
| profile1_contam0.5 | Fungi | species | Kraken2 | 8 | 8 | 36 | 0 | 18.18% | 100.00% | 0.308 |
| profile1_contam0.5 | Fungi | species | DIAMOND–MEGAN6 | 8 | 8 | 6 | 0 | 57.14% | 100.00% | 0.727 |
| profile1_contam0.5 | Fungi | species | Within-sample intersection | 8 | 8 | 5 | 0 | 61.54% | 100.00% | 0.762 |
| profile1_contam5 | Combined | family | Kraken2 | 28 | 27 | 26 | 1 | 50.94% | 96.43% | 0.667 |
| profile1_contam5 | Combined | family | DIAMOND–MEGAN6 | 28 | 25 | 4 | 3 | 86.21% | 89.29% | 0.877 |
| profile1_contam5 | Combined | family | Within-sample intersection | 28 | 24 | 2 | 4 | 92.31% | 85.71% | 0.889 |
| profile1_contam5 | Combined | genus | Kraken2 | 29 | 29 | 45 | 0 | 39.19% | 100.00% | 0.563 |
| profile1_contam5 | Combined | genus | DIAMOND–MEGAN6 | 29 | 29 | 7 | 0 | 80.56% | 100.00% | 0.892 |
| profile1_contam5 | Combined | genus | Within-sample intersection | 29 | 29 | 3 | 0 | 90.62% | 100.00% | 0.951 |
| profile1_contam5 | Combined | species | Kraken2 | 30 | 30 | 109 | 0 | 21.58% | 100.00% | 0.355 |
| profile1_contam5 | Combined | species | DIAMOND–MEGAN6 | 30 | 30 | 26 | 0 | 53.57% | 100.00% | 0.698 |
| profile1_contam5 | Combined | species | Within-sample intersection | 30 | 30 | 12 | 0 | 71.43% | 100.00% | 0.833 |
| profile1_contam5 | Bacteria | family | Kraken2 | 20 | 19 | 18 | 1 | 51.35% | 95.00% | 0.667 |
| profile1_contam5 | Bacteria | family | DIAMOND–MEGAN6 | 20 | 18 | 4 | 2 | 81.82% | 90.00% | 0.857 |
| profile1_contam5 | Bacteria | family | Within-sample intersection | 20 | 17 | 2 | 3 | 89.47% | 85.00% | 0.872 |
| profile1_contam5 | Bacteria | genus | Kraken2 | 21 | 21 | 32 | 0 | 39.62% | 100.00% | 0.568 |
| profile1_contam5 | Bacteria | genus | DIAMOND–MEGAN6 | 21 | 21 | 5 | 0 | 80.77% | 100.00% | 0.894 |
| profile1_contam5 | Bacteria | genus | Within-sample intersection | 21 | 21 | 2 | 0 | 91.30% | 100.00% | 0.955 |
| profile1_contam5 | Bacteria | species | Kraken2 | 22 | 22 | 80 | 0 | 21.57% | 100.00% | 0.355 |
| profile1_contam5 | Bacteria | species | DIAMOND–MEGAN6 | 22 | 22 | 21 | 0 | 51.16% | 100.00% | 0.677 |
| profile1_contam5 | Bacteria | species | Within-sample intersection | 22 | 22 | 8 | 0 | 73.33% | 100.00% | 0.846 |
| profile1_contam5 | Fungi | family | Kraken2 | 8 | 8 | 8 | 0 | 50.00% | 100.00% | 0.667 |
| profile1_contam5 | Fungi | family | DIAMOND–MEGAN6 | 8 | 7 | 0 | 1 | 100.00% | 87.50% | 0.933 |
| profile1_contam5 | Fungi | family | Within-sample intersection | 8 | 7 | 0 | 1 | 100.00% | 87.50% | 0.933 |
| profile1_contam5 | Fungi | genus | Kraken2 | 8 | 8 | 13 | 0 | 38.10% | 100.00% | 0.552 |
| profile1_contam5 | Fungi | genus | DIAMOND–MEGAN6 | 8 | 8 | 2 | 0 | 80.00% | 100.00% | 0.889 |
| profile1_contam5 | Fungi | genus | Within-sample intersection | 8 | 8 | 1 | 0 | 88.89% | 100.00% | 0.941 |
| profile1_contam5 | Fungi | species | Kraken2 | 8 | 8 | 29 | 0 | 21.62% | 100.00% | 0.356 |
| profile1_contam5 | Fungi | species | DIAMOND–MEGAN6 | 8 | 8 | 5 | 0 | 61.54% | 100.00% | 0.762 |
| profile1_contam5 | Fungi | species | Within-sample intersection | 8 | 8 | 4 | 0 | 66.67% | 100.00% | 0.800 |
| profile2_contam0 | Combined | family | Kraken2 | 28 | 27 | 24 | 1 | 52.94% | 96.43% | 0.684 |
| profile2_contam0 | Combined | family | DIAMOND–MEGAN6 | 28 | 25 | 3 | 3 | 89.29% | 89.29% | 0.893 |
| profile2_contam0 | Combined | family | Within-sample intersection | 28 | 24 | 1 | 4 | 96.00% | 85.71% | 0.906 |
| profile2_contam0 | Combined | genus | Kraken2 | 29 | 29 | 43 | 0 | 40.28% | 100.00% | 0.574 |
| profile2_contam0 | Combined | genus | DIAMOND–MEGAN6 | 29 | 29 | 6 | 0 | 82.86% | 100.00% | 0.906 |
| profile2_contam0 | Combined | genus | Within-sample intersection | 29 | 29 | 5 | 0 | 85.29% | 100.00% | 0.921 |
| profile2_contam0 | Combined | species | Kraken2 | 30 | 30 | 117 | 0 | 20.41% | 100.00% | 0.339 |
| profile2_contam0 | Combined | species | DIAMOND–MEGAN6 | 30 | 30 | 27 | 0 | 52.63% | 100.00% | 0.690 |
| profile2_contam0 | Combined | species | Within-sample intersection | 30 | 30 | 11 | 0 | 73.17% | 100.00% | 0.845 |
| profile2_contam0 | Bacteria | family | Kraken2 | 20 | 19 | 20 | 1 | 48.72% | 95.00% | 0.644 |
| profile2_contam0 | Bacteria | family | DIAMOND–MEGAN6 | 20 | 18 | 3 | 2 | 85.71% | 90.00% | 0.878 |
| profile2_contam0 | Bacteria | family | Within-sample intersection | 20 | 17 | 1 | 3 | 94.44% | 85.00% | 0.895 |
| profile2_contam0 | Bacteria | genus | Kraken2 | 21 | 21 | 33 | 0 | 38.89% | 100.00% | 0.560 |
| profile2_contam0 | Bacteria | genus | DIAMOND–MEGAN6 | 21 | 21 | 5 | 0 | 80.77% | 100.00% | 0.894 |
| profile2_contam0 | Bacteria | genus | Within-sample intersection | 21 | 21 | 4 | 0 | 84.00% | 100.00% | 0.913 |
| profile2_contam0 | Bacteria | species | Kraken2 | 22 | 22 | 86 | 0 | 20.37% | 100.00% | 0.338 |
| profile2_contam0 | Bacteria | species | DIAMOND–MEGAN6 | 22 | 22 | 23 | 0 | 48.89% | 100.00% | 0.657 |
| profile2_contam0 | Bacteria | species | Within-sample intersection | 22 | 22 | 7 | 0 | 75.86% | 100.00% | 0.863 |
| profile2_contam0 | Fungi | family | Kraken2 | 8 | 8 | 4 | 0 | 66.67% | 100.00% | 0.800 |
| profile2_contam0 | Fungi | family | DIAMOND–MEGAN6 | 8 | 7 | 0 | 1 | 100.00% | 87.50% | 0.933 |
| profile2_contam0 | Fungi | family | Within-sample intersection | 8 | 7 | 0 | 1 | 100.00% | 87.50% | 0.933 |

| Sample | Community | Rank | Result set | Known taxa | TP | FP | FN | Precision | Recall | F1 |
|---|---|---|---|---|---|---|---|---|---|---|
| profile2_contam0 | Fungi | genus | Kraken2 | 8 | 8 | 10 | 0 | 44.44% | 100.00% | 0.615 |
| profile2_contam0 | Fungi | genus | DIAMOND–MEGAN6 | 8 | 8 | 1 | 0 | 88.89% | 100.00% | 0.941 |
| profile2_contam0 | Fungi | genus | Within-sample intersection | 8 | 8 | 1 | 0 | 88.89% | 100.00% | 0.941 |
| profile2_contam0 | Fungi | species | Kraken2 | 8 | 8 | 31 | 0 | 20.51% | 100.00% | 0.340 |
| profile2_contam0 | Fungi | species | DIAMOND–MEGAN6 | 8 | 8 | 4 | 0 | 66.67% | 100.00% | 0.800 |
| profile2_contam0 | Fungi | species | Within-sample intersection | 8 | 8 | 4 | 0 | 66.67% | 100.00% | 0.800 |
| profile2_contam0.5 | Combined | family | Kraken2 | 28 | 27 | 25 | 1 | 51.92% | 96.43% | 0.675 |
| profile2_contam0.5 | Combined | family | DIAMOND–MEGAN6 | 28 | 25 | 3 | 3 | 89.29% | 89.29% | 0.893 |
| profile2_contam0.5 | Combined | family | Within-sample intersection | 28 | 24 | 1 | 4 | 96.00% | 85.71% | 0.906 |
| profile2_contam0.5 | Combined | genus | Kraken2 | 29 | 29 | 47 | 0 | 38.16% | 100.00% | 0.552 |
| profile2_contam0.5 | Combined | genus | DIAMOND–MEGAN6 | 29 | 29 | 7 | 0 | 80.56% | 100.00% | 0.892 |
| profile2_contam0.5 | Combined | genus | Within-sample intersection | 29 | 29 | 5 | 0 | 85.29% | 100.00% | 0.921 |
| profile2_contam0.5 | Combined | species | Kraken2 | 30 | 30 | 128 | 0 | 18.99% | 100.00% | 0.319 |
| profile2_contam0.5 | Combined | species | DIAMOND–MEGAN6 | 30 | 30 | 30 | 0 | 50.00% | 100.00% | 0.667 |
| profile2_contam0.5 | Combined | species | Within-sample intersection | 30 | 30 | 11 | 0 | 73.17% | 100.00% | 0.845 |
| profile2_contam0.5 | Bacteria | family | Kraken2 | 20 | 19 | 23 | 1 | 45.24% | 95.00% | 0.613 |
| profile2_contam0.5 | Bacteria | family | DIAMOND–MEGAN6 | 20 | 18 | 3 | 2 | 85.71% | 90.00% | 0.878 |
| profile2_contam0.5 | Bacteria | family | Within-sample intersection | 20 | 17 | 1 | 3 | 94.44% | 85.00% | 0.895 |
| profile2_contam0.5 | Bacteria | genus | Kraken2 | 21 | 21 | 37 | 0 | 36.21% | 100.00% | 0.532 |
| profile2_contam0.5 | Bacteria | genus | DIAMOND–MEGAN6 | 21 | 21 | 6 | 0 | 77.78% | 100.00% | 0.875 |
| profile2_contam0.5 | Bacteria | genus | Within-sample intersection | 21 | 21 | 4 | 0 | 84.00% | 100.00% | 0.913 |
| profile2_contam0.5 | Bacteria | species | Kraken2 | 22 | 22 | 95 | 0 | 18.80% | 100.00% | 0.317 |
| profile2_contam0.5 | Bacteria | species | DIAMOND–MEGAN6 | 22 | 22 | 25 | 0 | 46.81% | 100.00% | 0.638 |
| profile2_contam0.5 | Bacteria | species | Within-sample intersection | 22 | 22 | 7 | 0 | 75.86% | 100.00% | 0.863 |
| profile2_contam0.5 | Fungi | family | Kraken2 | 8 | 8 | 2 | 0 | 80.00% | 100.00% | 0.889 |
| profile2_contam0.5 | Fungi | family | DIAMOND–MEGAN6 | 8 | 7 | 0 | 1 | 100.00% | 87.50% | 0.933 |
| profile2_contam0.5 | Fungi | family | Within-sample intersection | 8 | 7 | 0 | 1 | 100.00% | 87.50% | 0.933 |
| profile2_contam0.5 | Fungi | genus | Kraken2 | 8 | 8 | 10 | 0 | 44.44% | 100.00% | 0.615 |
| profile2_contam0.5 | Fungi | genus | DIAMOND–MEGAN6 | 8 | 8 | 1 | 0 | 88.89% | 100.00% | 0.941 |
| profile2_contam0.5 | Fungi | genus | Within-sample intersection | 8 | 8 | 1 | 0 | 88.89% | 100.00% | 0.941 |
| profile2_contam0.5 | Fungi | species | Kraken2 | 8 | 8 | 33 | 0 | 19.51% | 100.00% | 0.327 |
| profile2_contam0.5 | Fungi | species | DIAMOND–MEGAN6 | 8 | 8 | 5 | 0 | 61.54% | 100.00% | 0.762 |
| profile2_contam0.5 | Fungi | species | Within-sample intersection | 8 | 8 | 4 | 0 | 66.67% | 100.00% | 0.800 |
| profile2_contam5 | Combined | family | Kraken2 | 28 | 27 | 29 | 1 | 48.21% | 96.43% | 0.643 |
| profile2_contam5 | Combined | family | DIAMOND–MEGAN6 | 28 | 25 | 3 | 3 | 89.29% | 89.29% | 0.893 |
| profile2_contam5 | Combined | family | Within-sample intersection | 28 | 24 | 1 | 4 | 96.00% | 85.71% | 0.906 |
| profile2_contam5 | Combined | genus | Kraken2 | 29 | 29 | 54 | 0 | 34.94% | 100.00% | 0.518 |
| profile2_contam5 | Combined | genus | DIAMOND–MEGAN6 | 29 | 29 | 7 | 0 | 80.56% | 100.00% | 0.892 |
| profile2_contam5 | Combined | genus | Within-sample intersection | 29 | 29 | 4 | 0 | 87.88% | 100.00% | 0.935 |
| profile2_contam5 | Combined | species | Kraken2 | 30 | 30 | 125 | 0 | 19.35% | 100.00% | 0.324 |
| profile2_contam5 | Combined | species | DIAMOND–MEGAN6 | 30 | 30 | 28 | 0 | 51.72% | 100.00% | 0.682 |
| profile2_contam5 | Combined | species | Within-sample intersection | 30 | 30 | 11 | 0 | 73.17% | 100.00% | 0.845 |
| profile2_contam5 | Bacteria | family | Kraken2 | 20 | 19 | 21 | 1 | 47.50% | 95.00% | 0.633 |
| profile2_contam5 | Bacteria | family | DIAMOND–MEGAN6 | 20 | 18 | 3 | 2 | 85.71% | 90.00% | 0.878 |
| profile2_contam5 | Bacteria | family | Within-sample intersection | 20 | 17 | 1 | 3 | 94.44% | 85.00% | 0.895 |
| profile2_contam5 | Bacteria | genus | Kraken2 | 21 | 21 | 40 | 0 | 34.43% | 100.00% | 0.512 |
| profile2_contam5 | Bacteria | genus | DIAMOND–MEGAN6 | 21 | 21 | 6 | 0 | 77.78% | 100.00% | 0.875 |
| profile2_contam5 | Bacteria | genus | Within-sample intersection | 21 | 21 | 3 | 0 | 87.50% | 100.00% | 0.933 |
| profile2_contam5 | Bacteria | species | Kraken2 | 22 | 22 | 87 | 0 | 20.18% | 100.00% | 0.336 |
| profile2_contam5 | Bacteria | species | DIAMOND–MEGAN6 | 22 | 22 | 25 | 0 | 46.81% | 100.00% | 0.638 |
| profile2_contam5 | Bacteria | species | Within-sample intersection | 22 | 22 | 8 | 0 | 73.33% | 100.00% | 0.846 |
| profile2_contam5 | Fungi | family | Kraken2 | 8 | 8 | 8 | 0 | 50.00% | 100.00% | 0.667 |

| Sample | Community | Rank | Result set | Known taxa | TP | FP | FN | Precision | Recall | F1 |
|---|---|---|---|---|---|---|---|---|---|---|
| profile2_contam5 | Fungi | family | DIAMOND–MEGAN6 | 8 | 7 | 0 | 1 | 100.00% | 87.50% | 0.933 |
| profile2_contam5 | Fungi | family | Within-sample intersection | 8 | 7 | 0 | 1 | 100.00% | 87.50% | 0.933 |
| profile2_contam5 | Fungi | genus | Kraken2 | 8 | 8 | 14 | 0 | 36.36% | 100.00% | 0.533 |
| profile2_contam5 | Fungi | genus | DIAMOND–MEGAN6 | 8 | 8 | 1 | 0 | 88.89% | 100.00% | 0.941 |
| profile2_contam5 | Fungi | genus | Within-sample intersection | 8 | 8 | 1 | 0 | 88.89% | 100.00% | 0.941 |
| profile2_contam5 | Fungi | species | Kraken2 | 8 | 8 | 38 | 0 | 17.39% | 100.00% | 0.296 |
| profile2_contam5 | Fungi | species | DIAMOND–MEGAN6 | 8 | 8 | 3 | 0 | 72.73% | 100.00% | 0.842 |
| profile2_contam5 | Fungi | species | Within-sample intersection | 8 | 8 | 3 | 0 | 72.73% | 100.00% | 0.842 |

Table S4. Taxon-detection benchmarking using simulated RNA-seq data. (A) Dataset-level analysis, with overlapping taxa defined by detections across all six samples within each workflow, not necessarily in the same sample. (B) Within-sample analysis, with overlapping taxa identified separately for each sample. Results are reported for combined bacterial and fungal taxa and for each group separately at the family, genus, and species levels. TP, FP, and FN represent detected source taxa, detected non-source taxa, and undetected source taxa, respectively. Overlap was determined from taxon labels before synonym reconciliation; differences in taxonomy and nomenclature may affect family-level scores. Sample identifiers indicate microbial expression profile and nominal host-read-pair proportion (0%, 0.5%, or 5%).
